# Locus coeruleus α-synuclein pathology impairs spatial encoding via hippocampal catecholamine imbalance

**DOI:** 10.64898/2026.12.18.775342

**Authors:** Weilin Chen, Nicolas F. Landgraf, Felix L. Struebing, Giacomo Berg, Theresa Niedermeier, Yuxiao Zhang, Yingyang He, Stefan Lässer, Johannes Gnörich, Pan Gao, Brigitte Nuscher, Ilias Masouris, Rudolf A. Werner, Günter Höglinger, Johanna Gentz, Gerda Mitteregger-Kretzschmar, Matthias Brendel, Thomas Koeglsperger, Paul L. C. Feyen, Jochen Herms, Lars Paeger

## Abstract

Cognitive dysfunction can precede the diagnosis of Parkinson’s disease (PD) and dementia with Lewy bodies, but underlying circuit mechanisms remain unclear. The locus coeruleus (LC) provides catecholaminergic input to the hippocampus and shows early vulnerability to α-synuclein pathology. Here, we show that LC-restricted expression of A53T α-synuclein in mice impairs hippocampal catecholamine signaling and spatial cognition. Forebrain innervation declined before detectable LC cell loss. *In vivo* imaging and translatome sequencing revealed impaired axonal mitochondrial transport, decreased calcium responsiveness and reduced noradrenaline release, while dopamine levels were preserved. This catecholamine imbalance impaired spatial task performance in mice. Translational hippocampal hyperactivity and LC axon loss in hippocampus were observed in putative prodromal PD patients and PD tissue, respectively. Our results contextualize LC-derived catecholamine imbalance as a neural correlate of the cognitive prodrome in α-synuclein pathologies. These data may inform precision medicine and digital health monitoring to refine and increase diagnostic and therapeutic success.

## INTRODUCTION

Parkinson’s disease (PD) and dementia with Lewy bodies are major clinical manifestations of Lewy body diseases (LBD), characterized by intraneuronal aggregation of α-synuclein (αSyn) into Lewy bodies and Lewy neurites^1^. Cognitive impairment and rapid eye movement (REM) sleep behavior disorder (RBD) can precede the clinical diagnosis of PD or dementia with Lewy bodies in their prodromal phase, highlighting neural circuit dysfunction before overt parkinsonism or dementia^2–5^. Cognitive changes provide a complementary perspective, as lower cognitive performance is associated with a greater risk of subsequent PD in population-based research^3,4,6^. Importantly, recent biomarker studies have linked αSyn pathology to cognitive impairment even before the clinical onset of PD and dementia with Lewy bodies^7,8^. However, the neural circuit mechanisms underlying this association remain poorly understood.

The locus coeruleus (LC), a brainstem noradrenergic nucleus with widespread forebrain projections, has been established as the primary source of dopamine and noradrenaline to the dorsal hippocampus and may provide an anatomical link between αSyn pathology and cognitive dysfunction^9^. Postmortem studies of incidental Lewy body pathology have identified αSyn inclusions in the LC but not in the substantia nigra^10^. Consistent with early brainstem involvement, neuromelanin-sensitive magnetic resonance imaging (MRI) detected abnormalities in this region in isolated RBD^11^. In diagnosed PD patients, reduced subcortical noradrenaline transporter (NET) binding is associated with RBD and cognitive impairment^12^. The hippocampus is a particularly relevant target of LC-released catecholamines, involved in the modulation of memory and spatial behavior. Hippocampal noradrenaline signaling through β1-adrenergic receptors supports the retrieval of contextual and spatial memories^13^. In addition, dopamine signaling through hippocampal D1/D5 receptors contributes to spatial learning and memory persistence^9,14,15^. At the circuit level, manipulating LC input to the hippocampal CA1 regions alters the reorganization of place-cell representations around rewarded locations^16^. These findings suggest that LC pathology could impair cognition by changing hippocampal neuromodulation and the spatial information represented by CA1 networks.

Whether LC αSyn pathology disrupts hippocampal noradrenaline and dopamine signaling together with CA1 spatial coding remains unclear. Experimental models have shown that LC-targeted human αSyn expression can produce local pathology including noradrenergic abnormalities and nonmotor deficits^17–19^. These findings raise the possibility that LC pathology contributes to disease evolution by disrupting connected forebrain circuits. How this pathology alters evoked hippocampal noradrenaline and dopamine signaling and spatial information carried by CA1 populations, however, remains unsolved.

Here, we selectively expressed A53T αSyn, a familial PD-associated mutant of αSyn, in the LC of mice to investigate the molecular, neurochemical, and circuit consequences of LC αSyn pathology. We found noradrenergic axon degeneration and dysfunction in the hippocampus, together with an imbalanced catecholaminergic synthesis machinery. This resulted in reduced hippocampal noradrenaline signaling, lower spatial information in CA1 neuronal activity and impaired spatial performance. These experiments were complemented by analyses of hippocampal noradrenergic innervation in postmortem tissue from control donors and individuals with incidental Lewy body pathology or PD, revealing the progressive loss of noradrenergic LC axons. The increased relative hippocampal [18F]fluorodeoxyglucose ([18F]FDG) uptake in a separate RBD cohort suggests activity changes in the hippocampus of patients. Together, these findings connect LC pathology with hippocampal dysfunction and identify this pathway as a candidate contributor to early spatial cognitive impairment in LBD.

## RESULTS

### LC-specific A53T expression induces α-synuclein pathology and reduces LC cell number

To investigate the consequences of αSyn pathology in the LC, we bilaterally injected a Cre-dependent adeno-associated virus (AAV) into the LC of mice expressing Cre recombinase under the control of the dopamine β-hydroxylase (DBH) promoter^20^. The AAV drove the expression of human αSyn carrying the A53T mutation together with the fluorescent protein mKate2 in noradrenergic neurons (A53T group). An AAV with the same serotype and promoter expressed mKate2 alone in the control group (mKate group; Figure 1A). We assessed AAV-induced expression of A53T αSyn at 1 and 3 months after bilateral LC injection. mKate2-positive somata were localized in the targeted LC, and tyrosine hydroxylase (TH)/mKate2 co-labeling typically ranged around 90% in both groups, with no significant difference between groups at either time point (Figures 1B and S1A). Human αSyn was detected in transduced LC neurons of A53T animals (Figure 1B).

**Figure 1.**
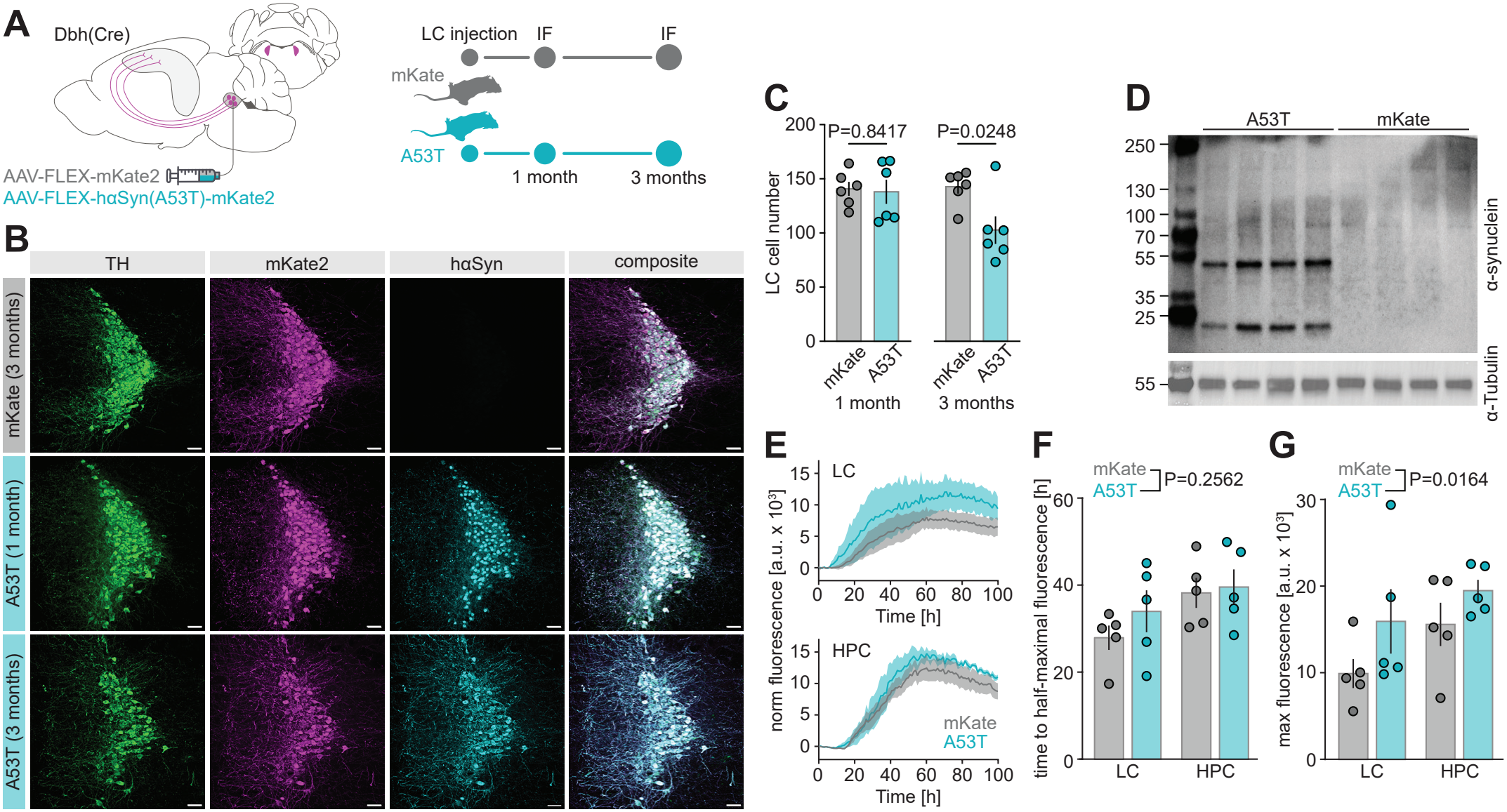
Characterization of LC-targeted A53T α-synuclein expression. **(A)** Schematic of locus coeruleus (LC) injections and experimental timeline. **(B)** Representative LC immunofluorescence 1 and 3 months after injection. Green, tyrosine hydroxylase (TH); magenta, mKate2; cyan, human α-synuclein (hαSyn). Scale bars, 50 µm. **(C)** LC cell counts at 1 month (left; p = 0.8417) and 3 months (right; p = 0.0248) after injection. n = 6 animals per group at each time point. **(D)** Immunoblot of LC tissue lysates collected 3 months after injection, probed for α-synuclein and the loading control α-tubulin. n = 4 animals per group. **(E)** Thioflavin T (ThT) fluorescence kinetics in the α-synuclein seed amplification assay (SAA) using LC and hippocampal (HPC) tissue homogenates from mKate and A53T mice at 3 months after injection. Technical replicates were averaged for each animal and brain region. Gray and cyan lines indicate mKate and A53T group means, respectively. Shaded bands indicate standard error of the mean (SEM). n = 5 animals per group and region. **(F)** Time to half-maximal ThT fluorescence in SAA. Two-way repeated-measures ANOVA: group, F(1,8) = 1.495, p = 0.2562; brain region, F(1,8) = 3.114, p = 0.1156; group x brain region interaction, F(1,8) = 0.2706, p = 0.6170. **(G)** Maximum ThT fluorescence in SAA. Two-way repeated-measures ANOVA: group, F(1,8) = 9.155, p = 0.0164; brain region, F(1,8) = 2.215, p = 0.1750; group x brain region interaction, F(1,8) = 0.1192, p = 0.7388. n = 5 animals per group. See also Figure S1.

We next examined pathological features associated with LC-specific A53T expression. A prominent post-translational modification of αSyn in Lewy bodies is αSyn phosphorylation at serine 129 (pS129)^21,22^. At 1 month after injection, pS129 immunoreactivity was already detectable in the somata of TH-positive LC neurons in A53T mice (Figures S1B,C), although TH-positive LC neuron counts did not differ significantly between groups at this time point (Figure 1C). The proportion of human αSyn-positive LC neurons exhibiting somatic pS129 immunoreactivity was significantly higher at 3 months than at 1 month after injection (Figure S1C). At 3 months, A53T mice also exhibited significantly lower LC neuron counts than controls (Figure 1C).

Given that αSyn aggregation is a pathological hallmark of synucleinopathies^23,24^, we next examined LC tissue for biochemical and histological evidence of aggregation. Immunoblotting of LC tissue collected at 3 months after injection detected monomeric αSyn and a ∼54-kDa αSyn-immunoreactive band consistent with an oligomeric species in A53T mice, whereas corresponding bands were not detected in controls (Figures 1D and S1D). In addition, we stained with Thioflavin S (ThS), a marker for amyloid-like β-sheet structures, and observed fluorescence in and around TH-positive LC neurons in A53T mice (Figure S1B).

We next asked whether LC-specific A53T expression was associated with the presence of seeding-competent αSyn species. Seed amplification assays (SAA) exploit the ability of pathological αSyn assemblies to induce the aggregation of monomeric αSyn^25^. We thus performed an SAA to assess αSyn seeding activity in LC and one of its projection targets, the hippocampus. Tissue homogenates from A53T and control mice were incubated with recombinant human αSyn monomers as the substrate. Across the two brain regions, reactions containing A53T-derived homogenates exhibited significantly higher maximal Thioflavin T (ThT) fluorescence than those containing control homogenates, whereas the time to half-maximal fluorescence (T_50_) did not differ significantly between groups (Figures 1E-G).

Collectively, these findings show that LC-specific A53T expression recapitulates multiple human synuclein pathology hallmarks, with somatic pS129 detectable as early as 1 month and reduced LC neuron counts at 3 months after injection.

### A53T mice show increased locomotion and impaired spatial task performance

The LC-noradrenergic system controls a variety of physiological and behavioral functions by its widespread projections across the brain^26,27^. We thus assessed multiple possible behavioral consequences of LC-specific A53T expression. Neither open-field center occupancy nor elevated zero-maze measures provided evidence of increased anxiety-related behavior at 1 or 3 months after injection (Figures S2A-D). Nevertheless, A53T mice showed increased mean speed and distance traveled in the open field and a similar trend in the elevated zero-maze after 3 months, but not 1 month (Figures 2A-C, S2B-D). Given the reduction of LC neurons and the emergence of behavioral alterations at 3 months after injection, we therefore focused subsequent behavioral and functional analyses primarily on the 3-month time point.

**Figure 2.**
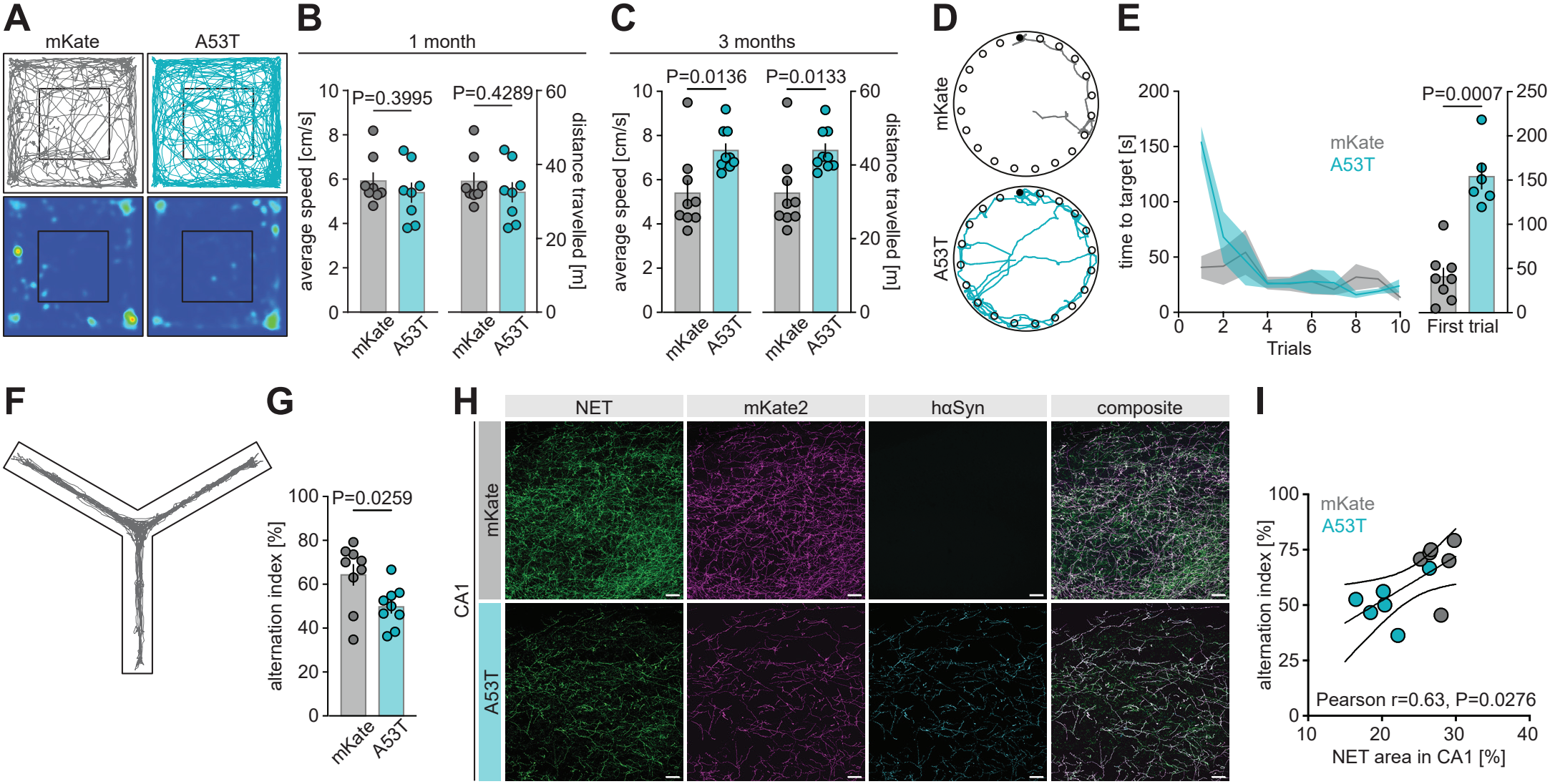
A53T mice show spatial memory deficits. **(A)** Representative trajectories (top) and spatial occupancy maps (bottom) of mKate and A53T mice during open-field exploration 3 months after injection. **(B)** Average speed (p = 0.3995) and total distance traveled (p = 0.4289) in the open field 1 month after injection. n = 8 animals per group. **(C)** Average speed (p = 0.0136) and total distance traveled (p = 0.0133) in the open field 3 months after injection. n = 9 animals per group. **(D)** Representative Barnes maze trajectories 3 months after injection. **(E)** Latency to enter the Barnes maze target hole during training trials 1-9 and to investigate the former target location during probe trial (trial 10) at 3 months after injection (left), with the between-group comparison for trial 1 (right; p = 0.0007). n = 8 mKate and 6 A53T animals. **(F)** Representative Y-maze trajectory 3 months after injection. **(G)** Y-maze alternation index 3 months after injection (p = 0.0259). n = 9 animals per group. **(H)** Representative CA1 immunofluorescence in mKate and A53T animals 3 months after injection. Green, noradrenaline transporter (NET); magenta, mKate2; cyan, human α-synuclein (hαSyn). Scale bars, 50 µm. **(I)** Relationship between Y-maze alternation index and CA1 NET-immunoreactive area. Each point represents one animal. Pearson r = 0.632, p=0.0276. n = 6 animals per group. See also Figure S2.

To assess spatial navigation and memory, we tested mice in the Barnes maze at 3 months after injection (Figure 2D). While both groups improved across training, A53T mice showed a pronounced deficit during the first acquisition trial after habituation. They took longer and traveled farther before entering the escape hole and made more visits to incorrect holes compared to mKate controls (Figures 2E and S2F,G). During this trial, all A53T mice adopted a random search strategy, whereas mKate controls displayed a mixture of direct, serial, and random search strategies (Figure S2H). These differences were less apparent during subsequent acquisition trials and the probe trial. Thus, the Barnes maze phenotype was most evident during initial task performance.

We also assessed spatial working memory by measuring spontaneous alternations in the Y-maze, a task that does not require prior learning of a fixed goal location (Figure 2F). Consistent with the Barnes maze results, A53T mice displayed an impaired behavioral performance in the Y-maze test, reflected by a lower alternation index than controls only at 3 months (Figure 2G), with no significant group difference at 1 month (Figure S2E).

Based on these results and given the prominent role of the dorsal hippocampus in the encoding of spatial information, we sought to determine whether Y-maze performance was associated with noradrenergic innervation of hippocampal CA1. Thus, we correlated axonal densities based on NET immunoreactivity, a molecular marker specific for noradrenergic axons^28^, with the animals’ spontaneous alternation index in the Y-maze. Notably, at 3 months after injection, NET densities were decreased in the hippocampus of A53T animals compared to mKate controls (Figure 2H). Across A53T and control animals, the spontaneous alternation index was positively associated with NET-immunoreactive area in the hippocampal CA1 (Figure 2I). Together, these findings connect LC-specific A53T expression to impaired spatial navigation and working memory, thus paralleling aspects of cognitive dysfunction observed in the progression of PD and dementia with Lewy bodies^29–31^.

### LC-specific A53T expression reduces noradrenergic innervation across forebrain regions

Although traditionally viewed as a diffuse noradrenergic projection system, the LC exhibits a topographic organization in which individual neurons preferentially innervate distinct subsets of brain regions^32^. Given this organization and the correlation between Y-maze performance and LC-CA1 axonal projection density, we asked whether the effects of LC-targeted αSyn pathology on noradrenergic innervation vary across forebrain regions. We quantified the NET-immunoreactive area in the hippocampal CA1 and CA3, medial prefrontal cortex (mPFC), basolateral and central amygdala and olfactory bulb at 1 and 3 months after injection (Figures 3A-C and S3A,B).

**Figure 3.**
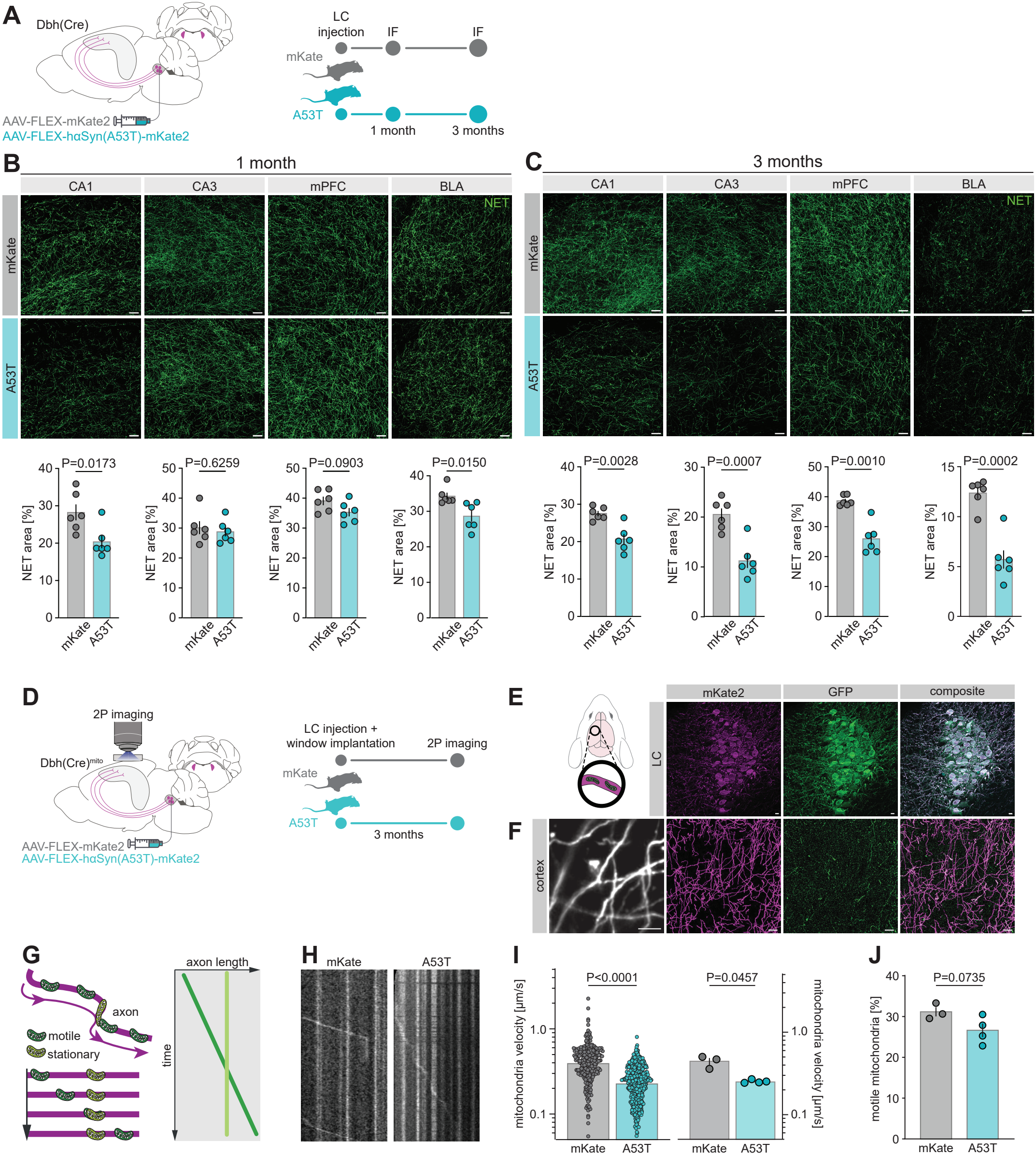
LC-targeted A53T expression reduces noradrenergic innervation across brain regions and the velocity of axonal mitochondrial transport. **(A)** Schematic of locus coeruleus (LC) injections and experimental timeline. **(B)** Representative noradrenaline transporter (NET) immunofluorescence and quantification of NET-immunoreactive area 1 month after injection in hippocampal CA1 (p = 0.0173) and CA3 (p = 0.6259), medial prefrontal cortex (mPFC; p = 0.0903) and basolateral amygdala (BLA; p = 0.0150). **(C)** Corresponding NET immunofluorescence images and quantification 3 months after injection for CA1 (p = 0.0028), CA3 (p = 0.0007), mPFC (p = 0.0010) and BLA (p = 0.0002). Comparisons are between mKate and A53T mice. n = 6 animals per group for each region and time point. Scale bars, 50 µm. See also Figure S3. **(D)** Surgical procedures and experimental timeline for two-photon imaging of cortical mitochondria in Dbh(Cre) x MitoTag mice. **(E)** Schematic of axonal mitochondrial transport (left) and representative locus coeruleus (LC) immunofluorescence (right). Magenta, mKate2; green, green fluorescent protein (GFP). Scale bars, 10 µm. **(F)** Representative cortical images acquired in vivo in the mKate2 channel (left) and after immunofluorescence staining (right). Magenta, mKate2; green, GFP. Scale bars, 10 µm (in vivo) and 50 µm (ex vivo). **(G)** Schematic of motile and stationary axonal mitochondria (left) and the corresponding schematic kymograph (right). **(H)** Representative kymographs of mitochondrial movement in mKate and A53T mice. **(I)** Velocity of motile mitochondria 3 months after injection, analyzed by individual mitochondrion (p < 0.0001; n = 278 mKate and 480 A53T mitochondria) and by animal mean (p = 0.0457; n = 3 mKate and 4 A53T animals). **(J)** Fraction of motile mitochondria per animal (p = 0.0735). n = 3 mKate and 4 A53T animals.

At 1 month, the NET-immunoreactive area was significantly reduced in CA1 and basolateral amygdala of A53T mice compared to mKate controls, but not in other brain regions examined (Figures 3B and S3A,B). By 3 months after injection, reductions were evident in all six regions assessed (Figures 3C and S3A,B). mKate2- and NET-positive immunoreactive areas were strongly correlated, indicating that a decreased NET area corresponds to a reduction in LC-derived innervation (Figure S3C). The regional pattern of LC axonal degeneration therefore broadened to further areas between 1 and 3 months (Figure S3D).

To examine the relationship between axonal changes and LC neuron loss, we assessed the association between CA1 NET-immunoreactive area and LC cell number. These measures were positively correlated at 3 months but not at 1 month (Figure S3E). Notably, axonal changes in CA1 and the basolateral amygdala preceded a detectable reduction in LC neuron counts (Figures 1C and 3B). The early reduction in forebrain axonal labeling prior to a detectable reduction in LC cell number is consistent with distal axonal vulnerability preceding somatic loss.

Collectively, these findings indicate that our model of LC-specific A53T expression recapitulates pathological features in LBD, including αSyn oligomerization and seeding activity, the formation of impairments in spatial navigation and working memory and the degeneration of forebrain LC axons before the loss of LC neurons in the brainstem.

### Axonal mitochondrial transport and calcium responses are impaired in A53T mice

Given the ongoing degeneration of LC forebrain projections, we sought to test whether the remaining axons are functionally impaired. Dysfunctional axons have been connected to αSyn oligomers, hindering the axonal transport of mitochondria^33,34^. We hypothesized that a deficit in mitochondrial transport might contribute to LC axon loss. To assess this, we crossed *Dbh*(Cre) mice with the MitoTag reporter line^35^, injected our custom-built AAVs and subsequently implanted a cortical window for chronic *in vivo* imaging of mitochondria transport (Figures 3D-F). We performed *in vivo* two-photon imaging using a mirror-free acousto-optic modulator-based system for dual-channel high frequency volume imaging of labeled mitochondria in mKate-positive cortical LC axons. As we previously reported using this methodology^36^, we detected abundant mitochondrial transport in cortical LC axons (Figures 3G,H). At 3 months after AAV delivery, mitochondrial velocity was significantly decreased in A53T mice compared to controls, both when analyzed individually and when summarized per animal (Figure 3I). The fraction of motile mitochondria was slightly lower, but did not differ significantly between groups (Figure 3J). Collectively, this argues for an αSyn-dependent impairment of LC mitochondrial transport.

In addition to inducing transport deficits, αSyn is known to interfere with mitochondrial calcium buffering and broadly disturbs calcium homeostasis in neurons. We therefore investigated whether αSyn pathology alters axonal calcium dynamics *in vivo*. To this end, we assessed calcium signaling in the remaining LC axons in CA1, where noradrenergic innervation was reduced by approximately 30% (Figure 3C). We co-expressed axon-targeted GCaMP6s^37^ with the A53T or control construct and implanted a chronic hippocampal imaging window (Figures 4A-D). Use of the same two-photon imaging approach as before confirmed overlapping GCaMP6s and mKate2 labeling of axons in CA1 3 months after AAV delivery (Figure 4C). We first tested whether stimulus-evoked calcium responses differ between groups. Air puffs directed to the whisker field evoked decreased axonal calcium responses in A53T mice compared to controls (Figures 4E-H). This reduction was evident at both the individual-axon and animal levels (Figures 4H,I). We then asked if these changes are apparent in spontaneous calcium events. In line with reduced evoked responses, during recordings without external stimulation, A53T axons also showed decreased frame-to-frame fluorescence changes and a shift toward smaller deconvolved amplitudes (Figures S4A-D), suggesting a phenotype of axonal calcium dynamics with reduced amplitude.

**Figure 4.**
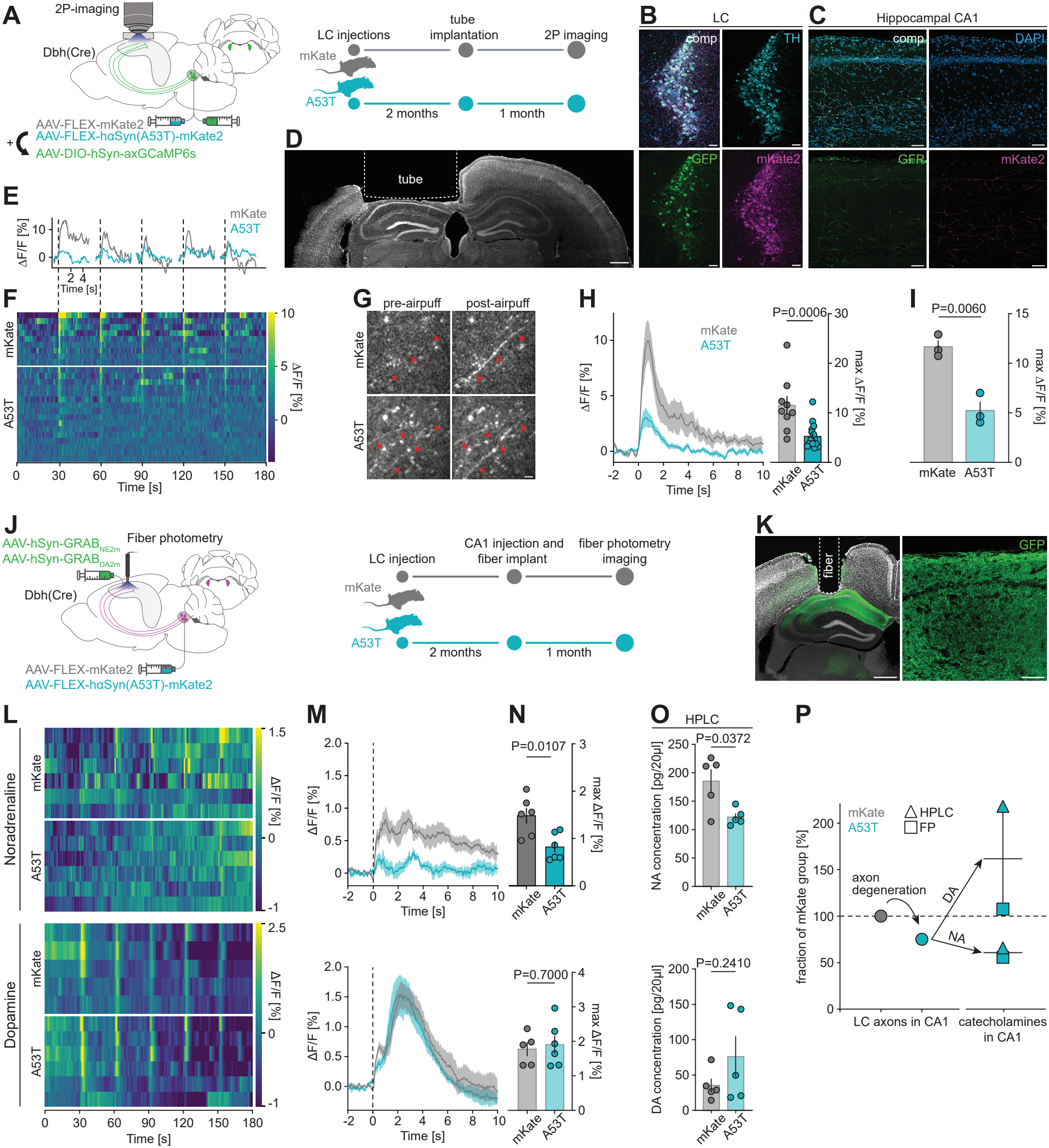
A53T mice show impaired LC axonal responses and hippocampal noradrenaline signaling. **(A)** Surgical procedures and experimental timeline for two-photon imaging of locus coeruleus (LC) axons in hippocampal CA1 of Dbh(Cre) mice. **(B)** Representative LC immunofluorescence. Green, green fluorescent protein (GFP); magenta, mKate2; cyan, tyrosine hydroxylase (TH). Scale bars, 50 µm. **(C)** Representative hippocampal CA1 immunofluorescence showing GFP (green), mKate2 (magenta) and DAPI-stained nuclei (blue). Scale bars, 50 µm. **(D)** Representative DAPI-stained coronal section showing the position of the hippocampal imaging window above CA1. Scale bar, 500 µm. **(E)** Representative axonal axGCaMP6s fluorescence traces (ΔF/F) from mKate (gray) and A53T (cyan) groups around each of 5 air puffs (0 s, dashed lines). **(F)** Heatmap of axonal axGCaMP6s fluorescence (ΔF/F) over the recording period in axons from mKate (top) and A53T (bottom) mice. Dashed vertical lines indicate the onset of the 5 air puffs. **(G)** Representative in vivo two-photon images of axGCaMP6s-labeled axons (arrows) in CA1 before (−2 s) and after (+1 s) an air-puff. Scale bar, 10 µm. **(H)** Mean axonal fluorescence response averaged per axon and aligned to air puff onset (0 s; left) and peak responses averaged per axon (right; p = 0.0006). n = 9 mKate and 16 A53T axons. **(I)** Peak axonal fluorescence responses were extracted after each air puff and averaged per animal (p = 0.0060). n = 3 animals per group. **(J)** Surgical procedures and experimental timeline for hippocampal catecholamine measurements via fiber photometry in Dbh(Cre) animals. **(K)** Representative immunofluorescence overview of the implantation site above the hippocampus (left) and enlarged CA1 view (right). Green, GFP; white, DAPI. Fiber placement is indicated in dashed white outline. Scale bars, 500 µm (left) and 50 µm (right). **(L)** Heatmaps of noradrenaline-sensor (top) and dopamine-sensor (bottom) fluorescence aligned to 5 foot shocks delivered at 30, 60, 90, 120 and 150 s. Responses are arranged by animal along the y axis. **(M)** Mean noradrenaline-sensor (top) and dopamine-sensor (bottom) fluorescence responses aligned to foot shock onset (0 s, dashed lines). **(N)** Peak sensor responses to foot shocks averaged per animal for the noradrenaline (top; p = 0.0107) and dopamine sensor (bottom; p = 0.7000). For (L)-(N), n = 6 animals per group in the noradrenaline-sensor cohort and n = 5 mKate and 6 A53T animals in the dopamine-sensor cohort. **(O)** Hippocampal noradrenaline (NA, top; p = 0.0372) and dopamine (DA, bottom; p = 0.2410) content measured by high-performance liquid chromatography (HPLC). n = 5 animals per group. **(P)** Schematic summarizing LC axonal degeneration in CA1 and the differential dopamine (DA) and noradrenaline (NA) findings from fiber photometry (FP) and HPLC in A53T versus mKate mice. See also Figure S4.

These data reveal mitochondrial transport and calcium-signaling abnormalities in LC projections in A53T mice across distinct target regions in parallel with LC axon degeneration. Collectively, these findings raise the question of whether the remaining axons could compensate for the loss of almost a third of the noradrenergic innervation in CA1 and maintain hippocampal catecholamine signaling.

### Hippocampal noradrenaline responses and tissue content are reduced in A53T mice

Although hippocampal dopamine has traditionally been attributed to dopaminergic projections from the ventral tegmental area (VTA), noradrenergic LC axons originating in the LC have been shown to account not only for the release of noradrenaline, but also for the majority of dopamine in the dorsal hippocampus^9,14,38^. In this region, LC axons co-release dopamine and noradrenaline to modulate CA1 neuronal activity underlying spatial memory^9,14,16^. We first investigated the origin of TH-positive axons in CA1. Consistent with previous work showing catecholaminergic innervation in this region is predominantly noradrenergic^9,38^, approximately 95% of TH-positive axonal labeling in CA1 was also positive for DBH (Figures S4E-H).

We therefore asked whether the structural, mitochondrial-transport and calcium-signaling impairments were accompanied by altered hippocampal catecholamine signals. We expressed the dopamine sensor GRAB-DA2m or the noradrenaline sensor GRAB-NE2m in CA1 and recorded fluorescence by fiber photometry during brief aversive, moderate foot shocks (Figures 4J,K). As expected, and in line with reduced calcium transients in axons, evoked noradrenaline release was reduced in A53T mice (Figures 4L-N, top). To our surprise, no significant group difference was detected in dopamine responses (Figures 4L-N, bottom). We tested the conclusiveness of our approach by comparison to animals expressing the catecholamine-insensitive GRAB-NEmut sensor, revealing no stimulus-evoked increases in fluorescence (Figures S4I-M).

We next asked whether this pattern of stimulus-evoked differences was also reflected in hippocampal catecholamine content. To this end, we microdissected hippocampal tissue and assessed catecholamine content separately by high-performance liquid chromatography (HPLC). Noradrenaline content was significantly reduced in A53T compared to control mice, whereas dopamine content did not differ significantly between groups (Figure 4O), supporting our *in vivo* observations.

LC-specific A53T expression was therefore associated with approximately 30% lower noradrenergic innervation in CA1, reduced noradrenaline release and lower hippocampal noradrenaline content, without a detectable group difference in the corresponding dopamine measurements (Figure 4P). These observations substantiate the existence of a hippocampal catecholamine imbalance in A53T mice.

### LC-specific RiboTRAP suggests altered catecholamine metabolism

Given the prominent roles of TH and DBH in the catecholamine biosynthesis, we asked whether altered expression of these enzymes in the remaining LC axons might contribute to the observed catecholamine imbalance. We therefore quantified TH and DBH immunoreactivity within reconstructed mKate2-positive axons in hippocampal CA1 (Figure S5A). TH and DBH signals were numerically lower in A53T mice, but neither difference was significant (Figure S5B).

To extend our analysis beyond TH and DBH, we examined ribosome-associated RNA in LC neurons after αSyn expression and employed an AAV-based, Cre-dependent translating ribosome affinity purification (TRAP) strategy^39,40^. Three months after AAV delivery, we isolated eGFP-L10a-tagged ribosomes from LC-containing hindbrain tissue of A53T and control animals and sequenced RNA from the TRAP and matched regional input fractions (Figures 5A,B). Principal component analysis (PCA) separated TRAP and regional input libraries along principal component 1 (PC1), which accounted for 54.7% of the variance (Figure 5C). As expected, the TRAP fraction was enriched for LC markers, including *Th*, *Dbh* and *Slc6a2* (Figure 5D). No individual gene met the transcriptome-wide false discovery rate (FDR) threshold of 0.1 in the TRAP comparison (Figure 5E), suggesting that A53T expression in mouse LC only leads to subtle changes in protein translation. We therefore asked whether functionally related transcripts shifted together. Among 12 curated gene sets, the catecholamine and synaptic vesicle gene set showed a coordinated shift toward lower RNA abundance in A53T TRAP samples (Figure 5F). The estimated changes for individual members of this gene set are shown for both fractions (Figure 5G). Given the role of DBH in converting dopamine to noradrenaline, we compared *Dbh* with the shared catecholamine synthesis and vesicular transport transcripts *Th*, *Ddc* and *Slc18a2*. Indeed, *Dbh* abundance relative to these transcripts was lower in A53T TRAP RNA (Figure 5H). Transcripts associated with calcium ion transport and regulation of calcium-dependent exocytosis also shifted toward lower abundance in A53T TRAP RNA, as did pathways related to the proteasome, autophagy and axonal transport (Figure 5F). Other processes that were previously linked to αSyn function, such as processing bodies or oxidative phosphorylation, remained non-significant in this exploratory gene set analysis.

**Figure 5.**
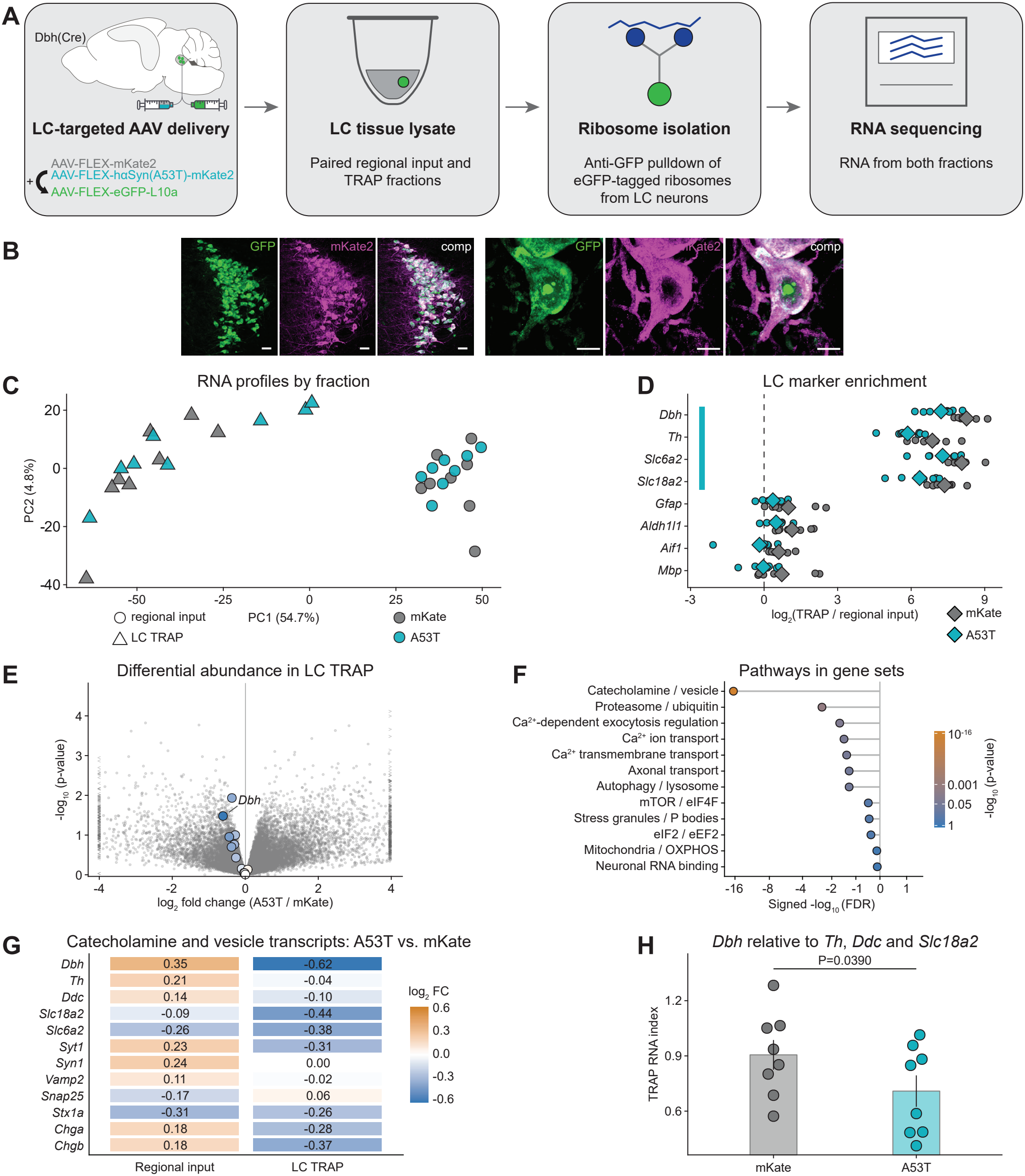
LC A53T expression alters ribosome-associated catecholamine and synaptic vesicle transcripts. **(A)** Schematic of adeno-associated virus (AAV) delivery to the locus coeruleus (LC) and collection of paired regional input RNA and LC RNA by translating ribosome affinity purification (TRAP), 3 months after injection. **(B)** Representative immunofluorescence images of the LC (left) and an LC neuron. Green, green fluorescent protein (GFP); magenta, mKate2. Scale bars, 50 µm (left) and 20 µm (right). **(C)** Principal-component analysis (PCA) of all 32 RNA libraries using the 1,000 most variable endogenous genes. Each point represents a library. Shape denotes RNA fraction and fill color denotes group. **(D)** Log2 (TRAP/regional input) ratios for selected LC and non-neuronal markers, calculated with a pseudocount of 1 transcript per million (TPM). Circles represent individual mice and diamonds indicate group means. The teal line identifies LC markers. **(E)** Gene-level differential RNA abundance in LC TRAP samples from A53T versus mKate mice. Outlined circles identify members of the curated catecholamine and synaptic vesicle gene set and are colored using the fold-change scale in (G). Edge chevrons indicate genes outside the displayed fold-change range. **(F)** Competitive rank tests of 12 curated gene sets in the LC TRAP comparison. Negative values indicate lower RNA abundance in A53T mice. **(G)** Log2 fold changes for members of the curated catecholamine and synaptic vesicle gene set in separate regional input and TRAP comparisons. Blue and orange indicate lower and higher RNA abundance in A53T, respectively; white indicates no change. **(H)** Dbh TRAP RNA abundance relative to the mean log2(TPM + 1) abundance of Th, Ddc and Slc18a2, with Dbh transformed in the same way (difference −0.41 log2 units, p = 0.0390). The bracket denotes the group difference from a linear model including sex and isolation. For (C)-(H), n = 8 animals per group.

Together, these findings identify coordinated changes in ribosome-associated catecholamine and synaptic vesicle transcripts, including lower *Dbh* abundance relative to other catecholamine-pathway transcripts. These findings point toward the conversion of dopamine to noradrenaline as a step at which LC αSyn pathology could disproportionately weaken noradrenergic signaling.

### CA1 neuronal activity carries less spatial information in A53T mice

The alterations in hippocampal catecholamine signaling, together with impaired Y-maze performance in A53T mice, prompted us to ask whether spatial coding in CA1 was altered during spatial exploration. We crossed *Dbh*(Cre) mice with *Thy1*-GCaMP6s mice^41^ and injected the double-transgenic mice with the A53T or control AAVs into the LC before implanting a gradient-index (GRIN) lens above CA1 for miniscope imaging (Figures 6A-D). At 3 months after surgery, we recorded CA1 neuronal calcium activity while mice explored the Y-maze (Figure 6E). Neither the number of neurons accepted for analysis per animal nor the distance traveled during the recording differed significantly between groups (Figures S6A,B).

**Figure 6.**
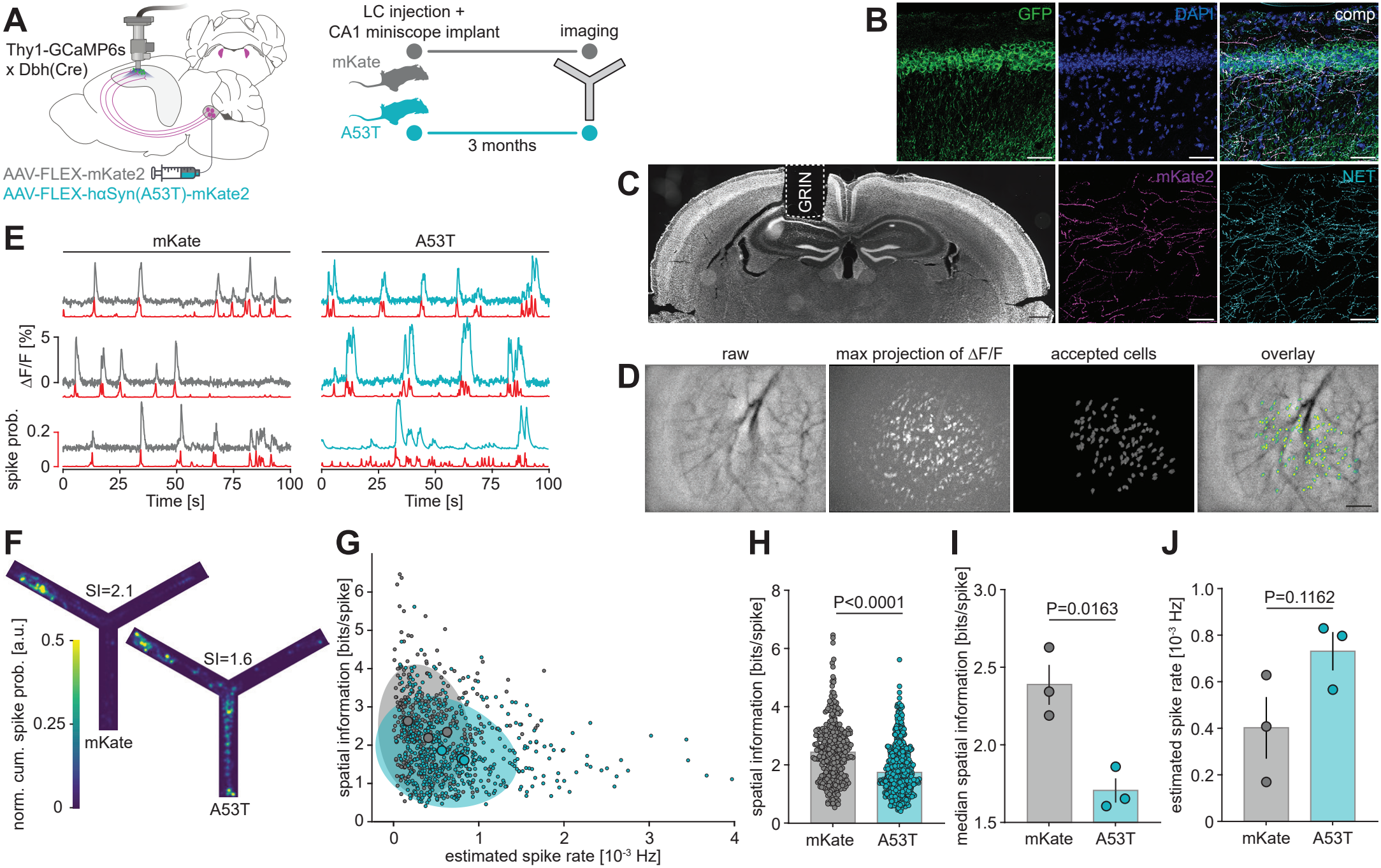
CA1 neuronal activity carries less spatial information in A53T mice. **(A)** Surgical procedures and experimental timeline for hippocampal miniscope recordings in Thy1-GCaMP6s x Dbh(Cre) mice. **(B)** Representative CA1 immunofluorescence. Green, green fluorescent protein (GFP); magenta, mKate2; cyan, noradrenaline transporter (NET); blue, DAPI. Scale bars, 50 µm. **(C)** Hippocampal DAPI staining showing gradient-index (GRIN) lens implantation site above CA1 (dashed white line). Scale bar, 500 µm. **(D)** Representative workflow for identifying neurons and extracting neuronal fluorescence traces. From left to right, the panels show the raw fluorescence images, the maximum-intensity projection of ΔF/F, the spatial footprints of neurons retained for analysis, and the overlay on the raw image. Scale bar, 100 µm. **(E)** Representative neuronal traces (ΔF/F) from mKate (gray) and A53T (cyan) animals, with corresponding inferred spike probabilities per second shown in red. **(F)** Example spatial activity maps of normalized cumulative spike probability from neurons recorded during Y-maze exploration, with their spatial information (SI) values. **(G)** Relationship between SI and estimated spike rate for individual neurons (small points) and animal means (large points). Shaded areas indicate the region of ≥50% of the maximum kernel density estimate of all neurons per group. **(H)** SI values for individual neurons during Y-maze exploration (p < 0.0001). **(I)** Median SI per animal during Y-maze exploration (p = 0.0163). **(J)** Mean estimated spike rate per animal during Y-maze exploration (p = 0.1162). For (G)-(J), n = 314 cells from 3 mKate animals and 526 cells from 3 A53T animals. See also Figure S6.

We inferred neuronal spiking activity from calcium traces using CASCADE^42^, a supervised framework trained on paired electrophysiological and calcium fluorescence recordings. We then calculated spatial information using the Skaggs measure, which relates activity in spatial bins to occupancy of those bins^43^ (Figure 6F). The pooled neuronal and median spatial information per animal were significantly reduced in A53T mice compared to controls (Figures 6G-I and S6C). The mean estimated spike rate was numerically, but not statistically, higher in A53T mice (Figures 6G,J). Ultimately, following LC-specific A53T expression, the aberrant catecholaminergic signaling resulted in reduced spatial information in CA1 neurons.

### Human cohorts show altered hippocampal noradrenergic innervation and relative FDG uptake

To assess the translational impact of our mouse findings into human disease conditions, we examined hippocampal noradrenergic innervation in human postmortem tissue and hippocampal glucose uptake in a separate imaging cohort.

First, we analyzed postmortem hippocampal tissue from control donors and donors with neuropathologically classified incidental Lewy body disease (iLBD) or PD (Figure 7A). Donor age and postmortem interval did not differ significantly across groups (Figures S7A,B). We performed immunofluorescent staining of DBH in hippocampal sections and quantified the area occupied by putative LC axons, as confirmed by DBH/TH colabeling in multiple sections (Figures 7B,C and S7C). Consistent with our findings in A53T mice, DBH immunofluorescence revealed reduced CA1 noradrenergic innervation in PD donors relative to controls (Figure 7D). In contrast, the iLBD group showed marked between-donor variation in DBH-positive innervation. Exploratory stratification based on this measurement identified higher- and lower-innervation subgroups. The higher-innervation subgroup showed greater DBH-positive area than controls, whereas the lower-innervation subgroup showed reduced innervation, similar to that observed in PD donors (Figure 7D). Across donors, DBH-positive innervation was negatively associated with Braak stage, which reflects the proposed progression of αSyn pathology^44^ (Figure 7E). These observations identify reduced hippocampal noradrenergic innervation in established PD and heterogeneous innervation in iLBD.

**Figure 7.**
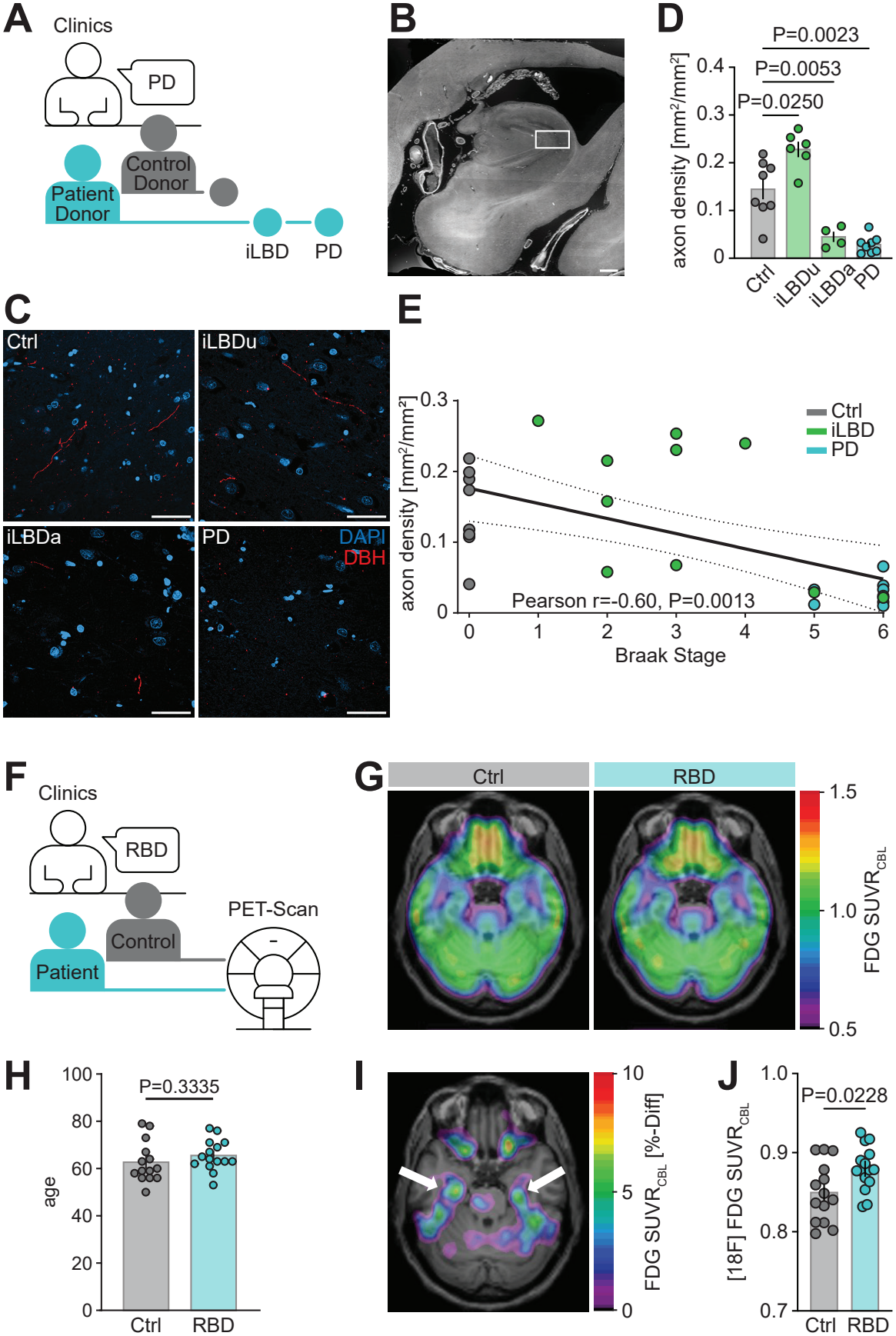
Reduced hippocampal noradrenergic innervation in Lewy body disease and increased hippocampal FDG uptake in REM sleep behavior disorder. **(A)** Workflow for postmortem tissue analysis in control (Ctrl), incidental Lewy body disease (iLBD) and Parkinson’s disease (PD) donors. **(B)** Overview of the DAPI-stained hippocampus, with the CA1 region selected for analysis outlined by a white rectangle. Scale bar, 500 µm. **(C)** Representative CA1 immunofluorescence from Ctrl, unaffected iLBD (iLBDu), affected iLBD (iLBDa) and PD donors. Unaffected and affected iLBD was determined by the LC axon innervation. Red, dopamine β-hydroxylase (DBH); blue, DAPI. Scale bars, 50 µm. **(D)** Quantification of DBH-positive axonal area in CA1. Welch’s one-way ANOVA: W(3, 9.792) = 43.87, p < 0.0001; Dunnett’s T3 multiple comparisons test: Ctrl vs. iLBDu, p = 0.0250; Ctrl vs. iLBDa, p = 0.0053; Ctrl vs. PD, p = 0.0023. n = 8 Ctrl, 6 iLBDu, 4 iLBDa and 8 PD donors. **(E)** Linear regression of CA1 DBH-positive axon density against Braak stage across Ctrl, iLBD and PD donors (n = 26, β = −0.0214, r = −0.6, R2 = 0.356, F(1,24) = 13.25, p = 0.0013). **(F)** Workflow for assessing hippocampal glucose metabolism using [18F]fluorodeoxyglucose ([18F]FDG) positron emission tomography (PET) in participants with rapid eye movement (REM)-sleep behavior disorder (RBD) and control participants (Ctrl). **(G)** Group-averaged axial [18F]FDG PET images from Ctrl and RBD participants. The color scale indicates the cerebellum-normalized standardized uptake value ratio (SUVRCBL). **(H)** Age distribution of Ctrl and RBD participants in the PET cohort (p = 0.3335). **(I)** Percentage difference in SUVRCBL between Ctrl and RBD groups. White arrows indicate the bilateral hippocampi. PET images are overlaid on a standard magnetic resonance imaging (MRI) template. **(J)** Individual hippocampal SUVRCBL values in Ctrl and RBD participants (p = 0.0228). For (G)-(J), n = 14 Ctrl and 15 RBD participants. See also Figure S7.

In light of the observed disease-associated changes in noradrenergic innervation patterns, we sought to investigate whether putative early LBD patients show similar functional signs as our LC-specific pathological mouse model. As RBD is considered a prodrome of dementia with Lewy bodies and PD, we subjected a cohort of clinically assessed RBD patients and healthy controls of similar age to [18F]FDG positron emission tomography (PET) to analyze activity patterns in the central nervous system (Figures 7F-H). Hippocampal FDG uptake normalized to cerebellar uptake was higher in the RBD group than in controls (Figures 7I,J).

Together, these findings reveal altered hippocampal noradrenergic innervation in iLBD and PD, as well as increased relative hippocampal glucose uptake in RBD participants, highlighting the translational relevance of the structural and functional abnormalities observed in A53T mice.

## DISCUSSION

This study combines cell-type restricted pathology with tools assessing axonal transport, stimulus-evoked calcium and catecholamine responses, ribosome-associated transcripts and single-cell resolved encoding of spatial information to examine how a localized LC perturbation affects downstream circuits and underlies prodromal symptoms of LBD. Our findings connect LC-specific A53T αSyn expression to impaired forebrain innervation, imbalanced hippocampal noradrenaline versus dopamine signaling and altered spatial behavior. The accompanying reduction in spatial information carried by CA1 neuronal activity links LC pathology to the quality of hippocampal representations. Together with the human postmortem and imaging observations, these results support dysfunction of the LC-hippocampus pathway as a candidate contributor to spatial cognitive vulnerability in PD and dementia with Lewy bodies.

Our model captures selected pathological features of human αSyn pathology while allowing the consequences of LC-specific αSyn expression to be examined. Human αSyn expression was accompanied by pS129 immunoreactivity, Thioflavin S labeling, oligomeric αSyn-immunoreactive species and reduced LC cell number, all of which are pathological hallmarks in human disease^1,22,45,46^ (Figures 1 and S1). In humans, αSyn seeding activity is detectable in the cerebrospinal fluid (CSF) of patients with early PD and individuals with prodromal features such as RBD or hyposmia^47^. In patients with prodromal features, CSF αSyn-SAA positivity has also been associated with an increased risk of subsequent phenoconversion to PD or dementia with Lewy bodies^48^. Higher seed-amplification signals observed with LC and hippocampal homogenates from A53T mice provide additional evidence that our model recapitulates a biochemical feature of αSyn pathology detectable in early symptomatic stages^49^. Previous LC-targeted αSyn models demonstrated local pathology, noradrenergic abnormalities and nonmotor behavioral deficits, but lacked either cell-type specificity^17^ or the loss of LC neurons^18^, a prominent hallmark of LBD. Our model thus extends these results and provides additional mechanistic insights into the consequence of LC noradrenergic system degeneration.

One prominent feature of our model is the early involvement of LC projections. Reduced forebrain axonal labeling in selected forebrain regions preceded a detectable reduction in LC cell number, consistent with distal axonal vulnerability and a possible dying-back pattern of degeneration^50,51^ (Figure 3). This compartmental vulnerability is relevant to human disease, as multimodal imaging in PD has identified noradrenergic terminal deficits disproportionate to LC somatic imaging changes^52^. Both observations together point toward a dying-back direction of degeneration and emphasize the importance of examining projection integrity alongside LC cell bodies.

Impaired axonal mitochondria transport provides one potential link between αSyn pathology and axonal vulnerability^53^. LC neurons maintain widespread projections, and their autonomous pacemaking activity can generate calcium-dependent mitochondrial oxidant stress^32,54^. In human neuronal models, αSyn oligomerization also impairs axonal mitochondrial transport^34^. In our study, slower mitochondrial movement in LC axons converges with changes in ribosome-associated transcripts that encode proteins involved in axonal and mitochondrial transport (Figures 3D-J and 5F). Impaired organelle trafficking could compromise the maintenance and function of distal axons, although the present time course does not establish whether mitochondrial transport deficits precede the earliest signs of axonal degeneration.

Importantly, structural denervation was accompanied by functional impairment in the remaining LC projections. At 3 months after injection, when behavioral deficits were evident, CA1 noradrenergic innervation was reduced by approximately 30% in A53T mice compared to controls, and the surviving LC axons showed decreased air-puff-evoked and smaller spontaneous calcium responses (Figures 4A-I and S4A-D). αSyn modulates neuronal calcium handling, and its accumulation can perturb calcium entry, sequestration and clearance^55,56^. Notably, LC-targeted αSyn overexpression reduces calcium currents, while A53T expression in vagal motoneurons induces calcium-channel downregulation and reduced activity-dependent calcium influx^57,58^. These findings suggest that altered calcium entry or intracellular handling could contribute to the attenuated responses observed in surviving LC projections.

Reduced aversive-stimulus-evoked noradrenaline release and lower hippocampal noradrenaline content further indicate that residual innervation did not fully compensate for the axon loss and maintain noradrenergic function (Figure 4). In line, we found altered ribosome-associated transcripts related to calcium ion transport and calcium-dependent exocytosis providing potential molecular correlates of these abnormalities (Figure 5). This interpretation is consistent with evidence that αSyn overexpression can impair synaptic vesicle recycling and neurotransmitter release^59^. Axonal density alone may therefore underestimate the functional consequences of LC pathology.

The catecholamine measurements raise the possibility of altered transmitter synthesis within the affected LC projections. LC axons are the main source of dopamine as well as noradrenaline to the dorsal hippocampus^9,14,60^. In our experiments, noradrenaline release and tissue content were reduced (Figure 4). The corresponding dopamine measurements did not differ between groups or were even numerically increased in A53T mice, leaving the effect on dopamine unresolved. Lower *Dbh* abundance relative to other catecholamine-pathway transcripts and numerically lower TH and DBH immunofluorescence suggest altered catecholamine synthesis as a candidate mechanism (Figures 5H and S5B). Because DBH converts dopamine to noradrenaline, reduced DBH activity could limit noradrenaline synthesis while increasing dopamine availability within the remaining projections. Such a shift could partially offset the consequences of reduced innervation for hippocampal dopamine availability, providing one possible explanation for the absence of a detectable reduction in dopamine release. This interpretation, however, remains hypothetical. Although VTA projections to the dorsal hippocampus were anatomically sparse in our data, they cannot be excluded as contributors to hippocampal dopamine signaling. Direct measurement of DBH activity, vesicular catecholamine composition and source-specific dopamine release will be needed to determine whether altered dopamine-to-noradrenaline conversion contributes to the observed phenotype.

We observed reduced CA1 spatial information in A53T mice during Y-maze investigation (Figure 6). Altered noradrenergic modulation offers a plausible connection between this phenotype and LC dysfunction. Noradrenaline can recruit CA1 interneurons through α1-adrenoceptors and increase inhibitory input to pyramidal neurons^61^. Its effects are nevertheless receptor- and context-dependent, as endogenous noradrenaline release from LC terminals can also enhance CA1 pyramidal spike output through β-adrenoceptors^62^. LC input further contributes to the reorganization of CA1 place representations during spatial reward learning^16^. Thus, reduced noradrenaline signaling could change how hippocampal networks represent salient spatial information. Establishing the responsible mechanism will require direct analysis of excitation and inhibition and interventions that restore noradrenergic signaling during spatial behavior.

The behavioral phenotype is compatible with impaired spatial working memory and difficulty during initial task performance. A53T mice showed reduced Y-maze performance and pronounced impairment during the first Barnes maze acquisition trial, followed by improvement and no sustained deficit in later acquisition or test trials (Figure 2). This pattern leaves room for contributions from attention, arousal, exploration or search strategy, particularly given the increased open-field locomotion. Cognitive changes preceding clinical LBD also involve attention and executive function, as demonstrated in longitudinal RBD cohorts^4^. Our assessed mouse behavioral tasks therefore parallel aspects of the cognitive dysfunction observed in the progression of PD and dementia with Lewy bodies.

The human postmortem findings provide complementary evidence of hippocampal noradrenergic involvement. Reduced DBH-positive CA1 innervation of donors with PD is consistent with the projection abnormalities observed in A53T mice (Figure 7). Incidental LBD showed heterogenous innervation, including donors with relatively high and low innervation. Such variation could reflect differences in disease stage, vulnerability or remodeling. Because the exploratory subgroups were defined by the innervation measurement itself, they cannot establish distinct disease trajectories. The human findings support the relevance of hippocampal projection pathology, while highlighting variation that merits investigation in larger, independently characterized cohorts. Reduction of NET-tracer binding in forebrain regions has been observed in PD patients^63,64^ and has been associated with poorer cognitive performance in PD participants with RBD^12^. In the independent RBD cohort, hippocampal FDG uptake relative to cerebellar uptake was increased. This observation is consistent with reports of relative hippocampal hypermetabolism within RBD-associated metabolic networks ^65^. Although relative FDG uptake is an indirect marker of regional glucose metabolism, which often represents neuronal activity, it cannot be equated with definitive neuronal firing. Both the PET and miniscope findings identify the hippocampus as a shared site of functional alteration.

Together, our findings support a model in which LC αSyn pathology compromises both the integrity and function of forebrain projections with consequences for hippocampal catecholamine signaling and spatial coding. Prospective assessments combining spatial cognitive testing with digital measures of everyday navigation, including GPS-derived metrics, could evaluate whether subtle navigational deficits are detectable during prodromal disease. Establishing their relationship to LC pathology and their diagnostic specificity will be essential for translating these observations into strategies for earlier detection and intervention.

### Limitations of the study

Our mouse model uses viral expression of the familial A53T αSyn variant and may not capture the gradual development of sporadic synucleinopathies. Furthermore, our design cannot distinguish mutation-specific effects from those of αSyn overexpression.

Although LC-targeted A53T αSyn expression produced forebrain denervation, altered hippocampal noradrenaline signaling, impaired spatial task performance and reduced spatial encoding, the mechanistic relationships among these outcomes remain unresolved. Selectively suppressing hippocampal noradrenergic signaling in control mice and restoring it in A53T mice would help to test whether reduced noradrenaline contributes to the behavioral deficits. Projection-specific interventions would further distinguish the contribution of hippocampal dysfunction from that of other affected LC targets.

Our ribosome-associated RNA measurements suggest changes in catecholamine synthesis pathways but do not directly establish altered protein abundance, enzymatic activity or synthesis rates. Quantification of DBH protein, together with direct measurements of DBH activity and dopamine-to-noradrenaline conversion, would help to determine whether impaired synthesis contributes to the noradrenaline deficit.

The postsynaptic consequences of reduced noradrenaline availability also remain incompletely defined. We did not assess adrenergic receptor abundance, sensitivity or downstream signaling, leaving the extent of compensatory adaptation unresolved. Cell-type-resolved electrophysiological recordings, combined with receptor-selective pharmacology, would help to determine how altered catecholamine modulation affects hippocampal interneurons, pyramidal neurons and the balance between excitation and inhibition.

Finally, *in vivo* catecholamine responses were measured during aversive stimulation, whereas spatial coding was assessed during exploration. Measuring noradrenaline during spatial behavior, ideally alongside CA1 activity, would test whether reduced task-related noradrenergic signaling accompanies impaired spatial coding and performance.

## SOURCE AVAILABILITY

### Lead contact

Requests for further information and resources should be directed to the lead contact, Lars Paeger.

### Materials availability

All materials are listed in the key resources table and are commercially available.

Plasmids generated in this study are available for ordering at Vectorbuilder (Vector ID: VB221025-1434eyb; Vector ID: VB220510-1034ykp). No other materials were generated in this study.

Any questions regarding the materials in this study should be addressed to the lead contact, Lars Paeger.

### Data and code availability

Original western blot images and microscopy data reported in this paper will be shared by the lead contact upon request. Any additional information required to reanalyze the data reported in this paper is available from the lead contact upon request.

## ACKNOWLEDGMENTS

We would like to thank Fang Zhang for outstanding technical assistance and laboratory management. We thank the whole team of the animal facility at the Center for Stroke and Dementia and Center for Neuropathology for their outstanding support. Especially, we thank Ekrem Göcmenoglu and Ljiljana Marinkovic for their dedicated animal husbandry and Manuela Schneider, Anne von Thaden, Carolin Sophie Ildiko Konrad for their continuous support in animal welfare and regulatory processes. We kindly thank Marcel Matt and Anke Jürgensonn for the best possible administrative support. We thank Sabina Tahirovic for expert support and fruitful discussions. We thank Nathaniel Heintz and the Antibody & Bioresource Core Facility at The Rockefeller University/Memorial Sloan Kettering Cancer Center for providing monoclonal antibodies HtzGFP_04 (clone 19F7) and HtzGFP_02 (clone 19C8) used for immunoprecipitation and enrichment of GFP-tagged ribosomes.

## AUTHOR CONTRIBUTIONS

Conceptualization: JH, PF, LP

Methodology: WC, NFL, FLS, PF

Investigation: WC, NFL, FLS, GB, TN, YZ, YH, SL, JG, PG, BN, JH

Visualization: WC, NFL, FLS, GB, TN, JG, MB, LP Funding acquisition: FLS, TK, JH, MB, GH, LP Project administration: JH, LP

Supervision: MB, TK, PF, JH, LP

Writing – original draft: NFL, LP

Writing – review & editing: ALL AUTHORS

## DECLARATION OF GENERATIVE AI AND AI-ASSISTED TECHNOLOGIES

During the preparation of this work, the authors used ChatGPT (OpenAI; model GPT-6.1) to create custom-written Python scripts and to revise author-written text to improve clarity and language. After using this tool or service, the authors reviewed and edited the content as needed and take full responsibility for the content of the publication.

## SUPPLEMENTAL INFORMATION

Document S1. Figures S1-S7

Document S2. Tables S1 and S2

## STAR★METHODS

### EXPERIMENTAL MODEL AND STUDY PARTICIPANT DETAILS

#### Animals

Male and female *Dbh*(Cre)^20^ (Jackson Laboratory; JAX# 033951; RRID:IMSR_JAX:033951), *Thy1*-GCaMP6s x *Dbh*(Cre)^41^ (Jackson Laboratory; JAX #028866; RRID:IMSR_JAX:028866) or MitoTag x *Dbh*(Cre)^35^ (Jackson Laboratory; JAX# 032675; RRID:IMSR_JAX:032675) mice (3-4 months old) were bred and housed at the animal facility of the Center for Stroke and Dementia (Munich, Germany). Mice were maintained on a 12-h light/dark cycle with food and water ad libitum. All animal procedures were approved by the Government of Upper Bavaria and conducted in accordance with the institutional guidelines of the Ludwig-Maximilians University of Munich, Germany.

#### Human postmortem tissue

Formalin-fixed, paraffin-embedded (FFPE) tissue sections (5 µm) were obtained from the Parkinson’s Disease (PD) and Multiple Sclerosis Brain Bank at Imperial College London. Written informed consent for research use of samples and clinical data was obtained from all participants or their legal representatives in accordance with local institutional guidelines and the Declaration of Helsinki. Cases with postmortem intervals of ≤49 h at different Lewy body pathology (LBP) stages were included: controls (LBP Braak stage 0; n=8), incidental Lewy body disease (iLBD; LBP Braak stages 1-6 without clinical symptoms; n=10) and PD (LBP Braak stages 5-6 with clinical symptoms; n=8). Age and sex were balanced across groups, with no significant differences. Ethical approval (#21-0547) for the study was obtained from the local authorities and the ethics board at Ludwig-Maximilians University of Munich, Germany. To protect participant privacy and minimize the risk of re-identification, demographic and clinical information is reported in aggregate form where appropriate. Demographic and neuropathological characteristics of the human tissue donors are provided in Table S1.

#### Human participants: RBD and control imaging cohort

Control and RBD participants were identified as such in a sleep laboratory. Written informed consent was obtained from the participants in accordance with local institutional guidelines. The imaging cohort comprised 15 patients with RBD (14 males and 1 female; mean age, 65.5 ± 1.7 years) and 14 healthy controls (12 males and 2 females; mean age, 62.5 ± 2.4 years). Age was balanced across groups, with no significant differences. Ethics approval (#21-0721) for the study was obtained from the local authorities and the ethics board at Ludwig-Maximilians University of Munich, Germany. Participant demographics, screening questionnaire scores and olfactory dysfunction status are provided in Table S2.

### METHOD DETAILS

#### Surgical procedures

For LC injections, mice were anesthetized with medetomidine (0.5 mg/kg), midazolam (5 mg/kg) and fentanyl (0.05 mg/kg) and received dexamethasone (10 µg/kg) to reduce inflammatory responses before placement in a stereotactic frame (Neurostar Stereotaxic Robot; Neurostar). Bilateral injections into the locus coeruleus (LC; AP −5.5 mm, ML ±0.8 mm, DV 3.8 mm from bregma) consisted of 600 nl AAV-A53T-mKate2 (pAAV[FLEXon]-EF1A>LL:rev({hSNCA[NM_001375286.1](A53T)(ns)} :P2A:mKate2) :rev(LL):WPRE; Vectorbuilder; ID VB221025-1434eyb) or AAV-mKate2 (pAAV[FLEXon]-EF1A>LL:rev(mKate2):rev(LL):WPRE; Vectorbuilder; ID VB220510-1034ykp). For two-photon axonal imaging, 300 nl AAV5-hSyn1-FLEX-axGCaMP6s (Addgene; Cat# 112010-AAV5; RRID:Addgene_112010) was mixed with 300 nl of either AAV-A53T-mKate2 or AAV-mKate2 for LC injection.

Cortical cranial windows were implanted during the same surgery. A 4-mm craniotomy centred on bregma was drilled using an automated Neurostar drilling system until the skull disk could be removed manually. The dura was removed from both hemispheres, and a 4-mm circular glass coverslip was placed over the craniotomy and secured with tissue adhesive (Surgibond Tissue Adhesive; Praxisdienst; Cat# 190740). The exposed skull was covered with dental cement (Gradia Direct Flo BW; Spree Dental; Cat# 2485494). A custom headbar with a central opening was placed over the window, and the adhesive was cured with UV light.

For miniscope experiments, the cortex was aspirated at AP −2.0 mm and ML +1.15 mm from bregma until the corpus callosum was exposed. A straight, 1-mm-diameter GRIN lens (ProView Integrated Lenses; Inscopix; Cat# 1050-004637) was lowered to DV 1.35 mm from the skull surface and secured to the skull with dental cement during the same surgery as the LC injection.

For fiber photometry, a second surgery was performed 2 months later. After skin excision and periosteum removal, the exposed skull was lightly scored with a scalpel. A self-etch adhesive (iBond Self Etch; Kulzer; Cat# 66046243) was applied and activated. AAV9-hsyn-DA2m(DA4.4) (WZ Biosciences; Cat# YL002009-AV9-PUB), AAV9-hsyn-NE2m(NE3.1) (WZ Biosciences; Cat# YL003008-AV9) or AAV9-hSyn-NE2mmut(NE3.1mut) (WZ Biosciences; Cat# YL003010-AV9) (300 nl) was injected unilaterally at AP −2.0 mm, ML +1.5 mm and DV 1.2 mm from bregma. An optic cannula (RWD; Cat# R-FOC-BL400C-50NA) (3.5 mm long) was implanted 100 µm above the injection site.

For two-photon axonal imaging, a hippocampal window was created 2 months after LC injection by aspirating the cortex at AP −2.0 mm and ML +1.5 mm until the corpus callosum was exposed. A metal tube with a glass disk covering its base was lowered into the aspiration cavity. The tube and a metal headbar were fixed to the skull with dental cement.

After surgery, mice received enrofloxacin (5 mg/kg), carprofen (25 mg/kg) and buprenorphine (0.1 mg/kg). Anaesthesia was reversed with atipamezole (2.5 mg/kg) and flumazenil (0.5 mg/kg). For 3 days after surgery, carprofen (20 mg/kg/day) was provided in the drinking water. Behavioral testing and tissue collection happened 1 or 3 months after LC injection. For experiments combining behavioral testing with *in vivo* imaging, mice were allowed to recover for 4 weeks after the final surgery.

#### Barnes maze

During the habituation trial on Day 1, the animals were placed into the Barnes Maze and guided to the hole where they stayed for 1 min, followed by 9 acquisition learning trials on 3 consecutive days, where the animals had 5 min to find the hole. During the test trial on day 5, the escape hole was removed and the animal had 1 min to investigate the maze. A top-view camera (Basler a2A1920-160umBAS; Basler; Cat# 107820) captured frames at 30 Hz and DeepLabCut (version 2.3.8; DeepLabCut project; https://github.com/deeplabcut/deeplabcut; RRID:SCR_021391) was used to track body parts of the animals. Analysis was performed using custom-written Python scripts that allowed for an automated identification of hole visits. The different strategies were “Serial” (having more than 2 adjacent holes visited consecutively), “Direct” (reaching the correct hole after fewer than 3 wrong holes visited and the first hole visited adjacent to the correct hole) and “Random” (neither “Serial” nor “Direct” with more than 2 visits to the center).

#### Y-maze

Mice were acclimatized to the behavioral testing room for at least 1 h before testing. Each mouse freely explored the maze for 5 min while being recorded with an overhead camera. A custom Python script analyzed DeepLabCut (version 2.3.8; DeepLabCut project; https://github.com/deeplabcut/deeplabcut; RRID:SCR_021391)-derived body-part coordinates relative to the three Y-maze arms and central region. An arm entry was registered when at least 15 of 21 body parts encompassing head, trunk and tail base were located within the same arm. Arm occupancy was maintained until none of 19 head and trunk landmarks remained within that arm and at least one was detected outside it. Following an exit, the animal was assigned to the central region until the criteria for a subsequent arm entry were met. Each automatically analyzed video was reviewed manually and corrected where necessary. During manual review, an arm entry was scored once all four paws were within the arm. Spontaneous alternation was defined as three consecutive arm entries into three different arms, assessed using overlapping triplets of entries. The alternation index was calculated as

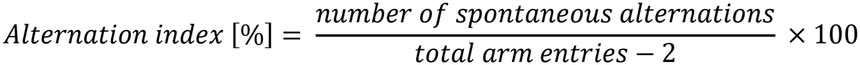

#### Elevated zero maze

Mice were acclimated to the behavioral testing room for at least 1 h before the experiment, then placed into a closed quadrant and allowed to explore the apparatus freely for 5 min. Behavior was recorded with an overhead camera and analyzed using ANY-maze (version 7.49; Stoelting Co.; RRID:SCR_014289). A quadrant entry was defined as placement of all four paws within a quadrant.

#### Open field

The open-field arena was a square polyvinyl chloride (PVC) enclosure measuring 40 × 40 × 40 cm^3^. Before testing, mice were acclimated to the behavioral testing room for 30 - 60 min. Each mouse was allowed to explore the arena freely for 10 min. Behavior was recorded with an overhead camera and analyzed using ANY-maze (version 7.49; Stoelting Co.; RRID:SCR_014289). The arena was virtually divided into center and peripheral zones for analysis.

#### Fiber photometry

Fluorescence was recorded using a Neuroscience Console 500 (Model NC500; Doric Lenses) coupled to a third-generation integrated fluorescence mini cube (Model iIFMC6; Doric Lenses). Signal and isosbestic reference excitation were provided at 465 and 405 nm, respectively, with modulation frequencies of 209 and 333 Hz. LED control voltages ranged from 0.1 to 1.5 V. Excitation light was delivered and fluorescence collected through the same optical fiber. Fluorescence components associated with each excitation wavelength were separated by lock-in demodulation and the demodulated signals were recorded at 100 Hz. Raw traces were extracted using custom Python scripts and low-pass filtered with a second-order Butterworth filter (10-Hz cut-off; zero-phase filtering). The isosbestic trace was fitted to the signal trace by linear regression, and the fitted trace was used to estimate motion-related fluorescence as follows:

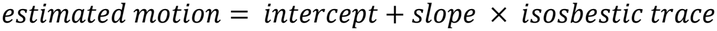

Dopamine- or noradrenaline-dependent fluorescence changes were expressed as percentage signal change relative to the estimated motion component:

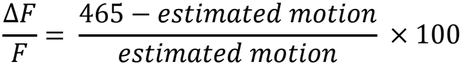

An overhead camera captured frames at 30 frames/s. Electrical pulses synchronized the video with fluorescence acquisition. Body-part coordinates were tracked using DeepLabCut^66^ (version 2.3.8; DeepLabCut project; https://github.com/deeplabcut/deeplabcut; RRID:SCR_021391) and coordinates from reliably tracked body parts were averaged to estimate the animal’s position in each frame.

To assess dopamine and noradrenaline release in response to an aversive stimulus, freely moving mice received 5 mild foot shocks (0.6 mA for 1 s) at 30-s interstimulus intervals. Shock-aligned electrical signals identified the event onsets. For each event, the ΔF/F trace was normalized via baseline subtraction using the 1-s period preceding shock onset. Peak ΔF/F and positive area under the curve (AUC) were calculated for the 10-s window after each event and peri-event values and traces were then averaged for each animal. The frame-by-frame animal position was used to assess shock-associated movement.

#### Two-photon axonal imaging

Head-fixed mice were positioned under the 16x objective of an acousto-optic two-photon microscope (FEMTO3D ATLAS; Femtonics). Volumes measuring 100 x 100 x 15 µm^3^ were sampled at a lateral pixel size of 0.65 µm and a z-spacing of 1.5 µm across 10 z-planes. Two alternating lasers were used (920 nm for axGCaMP6s and 1040 nm for mKate2), enabling imaging at 10 Hz per wavelength in regions identified by mKate2 signal, independent of GCaMP-dependent activity. Preprocessing and analysis were performed using custom Python scripts unless otherwise stated. A mean-intensity projection was calculated along the z-axis. Temporal and spatial smoothing used a 3 frames moving-average filter and Gaussian blur, respectively, and motion correction was performed using Suite2p^67^ (version 1.1.0; https://github.com/Mouseland/suite2p; RRID:SCR_016434). A maximum-intensity projection of the time series was generated in Fiji (ImageJ version 1.54p; Fiji project (fiji.sc); RRID:SCR_002285). Axons were identified by mKate2-positive pixels and regions of interest (ROIs) were manually drawn around each axon. Mean fluorescence was extracted from each ROI for every frame.

5 air puffs to the face, separated by 30 s, served as aversive stimuli. Electrical signals marked each air-puff onset and were aligned to the fluorescence trace. Photobleaching of the axonal GCaMP6s signal was corrected by dividing the trace by a fitted double-exponential decay function containing a constant offset to obtain a ΔF/F trace. Traces were aligned to the air puff stimulus onset and a window from 2 s before to 15 s after onset was extracted for each event. Each response was normalized by subtracting and dividing the trace by the mean fluorescence during the pre-stimulus period (−2 to −0.1 s from event onset). Peak ΔF/F and the area under the curve were calculated separately for each event over the post-stimulus interval (0 to 10 s from event onset). Peri-event values and traces were averaged within each recording.

To assess spontaneous axonal activity, 5-min hippocampal recordings were collected without external stimulation. Photobleaching was corrected by fitting a double-exponential function with a constant offset to the raw fluorescent trace before it was subtracted, followed by the division of the resulting trace by the fitted one. For each axon, fluorescence variability was characterized by the mean absolute difference between consecutive frames. For deconvolved amplitude analysis, raw fluorescence traces were processed separately using Suite2p’s maximin baseline correction with a 60 s baseline window and Gaussian smoothing with σ = 10 frames. Baseline-corrected traces were deconvolved using the OASIS algorithm implemented in Suite2p with a calcium decay time constant of 0.8 s to estimate calcium-event activity over time. Deconvolved amplitudes were retained in arbitrary units. Nonzero deconvolved amplitudes were binned in histograms using an amplitude bin width of 0.1, and the number of samples in each bin was counted for each axonal recording. An exponential function was fitted to the mean bin counts across recordings and subtracted from each recording’s histogram to remove the common exponential decay component. Residual counts were then averaged across bins with centers within the amplitude ranges 0 ≤ x ≤ 0.5 and 0.5 ≤ x ≤ ∞, yielding two residual measures per axon.

#### Two-photon mitochondrial imaging

3 weeks after surgery, mice were gradually habituated to head restraint and the running wheel across multiple training sessions before awake *in vivo* imaging. Imaging was performed using a Femtonics FEMTO3D ATLAS microscope (FEMTO3D ATLAS; Femtonics) with a Coherent Fidelity laser (1040 nm) and a tunable Coherent Chameleon Ultra laser (920 nm) to excite mKate2 and GFP, respectively. The filter cube contained a 565-nm dichroic mirror, a 520/60-nm green bandpass filter and a 650/100-nm red bandpass filter. Mice were imaged 3 months after injection in three regions per animal. Before each session, windows were cleaned with water and assessed for infections or instability using wide-field reflection and two-photon microscopy.

Within each session, mKate2 and A53T animals were alternated to minimize batch effects. Imaging volumes were acquired 40-100 µm below the pia. Each location was first imaged at 1040 nm to obtain a structural reference. Mitochondria were then imaged at 920 nm for 10 min per location, with average laser power at the focal plane kept below 60 mW. Each volume measured 50 x 50 x 60 µm and was sampled at 252 x 252 x 200 pixels (0.198 µm/pixel; 0.3-µm z-spacing; 200 planes; pixel dwell time, 0.0597 µs). Volumes were acquired every 1.5 s (∼0.66 Hz), yielding 397 stacks per recording. Imaging used a Nikon 25x/1.2-NA objective.

For mitochondrial velocity analysis, the 200 image planes were divided into 5 substacks with 3-plane overlap and flattened to generate five time series, each containing 396 frames and covering 12 µm in z. Projections were motion-corrected using NoRMCorre in the EZCalcium MATLAB package^68^. For each imaging volume, up to 40 axons were traced manually in the 1040-nm reference image in ImageJ (Fiji; ImageJ version 1.54p; Fiji project (fiji.sc); RRID:SCR_002285). Each path was transferred to the corresponding flattened 920-nm recording, and a kymograph was generated using Fiji’s Multi Kymograph tool with a line width of 5 pixels. Kymographs were analyzed using Kymobutler (Fiji plugin or online tool).

A detection threshold of 0.10, a minimum object size of 10 pixels and a minimum track duration of 8 consecutive frames were used. Tracks were reviewed manually to exclude residual motion artefacts and noise. The velocity distribution was bimodal, with a local minimum at approximately 0.03 µm/s. This value was used to classify mitochondria as moving (>0.03 µm/s) or stationary (<0.03 µm/s). Classification at the cut-off showed 99.85% accordance as shown before^36^.

#### Miniscope recording

Once per week for 8 consecutive weeks, mice explored a Y-maze for 10 min to familiarize them with the arena. During the test, neuronal activity was recorded for 10 min in the familiar maze. Neural activity was recorded at 20 Hz using an Inscopix nVoke 2.0 system (RRID:SCR_023028). An overhead camera was triggered by the Inscopix system at 30 fps to synchronize video with neural recordings. The body-part coordinates were obtained using DeepLabCut^66^ (version 2.3.8; DeepLabCut project; https://github.com/deeplabcut/deeplabcut; RRID:SCR_021391). Neural recordings were processed in IDPS (Inscopix Data Processing Software, version 1.9.8; Inscopix) using 2x spatial and 2x temporal downsampling, followed by spatial bandpass filtering (low and high cutoffs of 0.005 and 0.5, respectively) and motion correction. Cells were identified using constrained non-negative matrix factorization for microendoscopic data (CNMF-E). Spatial (area ≥ 50 pixels, circularity ≥ 0.4, axis ratio ≤ 5, perimeter ≥ 20 pixels and exactly one footprint component) and temporal (fit_delta ≤ −6 and fit_raw ≤ −40) quality control of identified cells was performed with custom Python scripts and CaImAn ^69^ (version 1.13.2; https://github.com/flatironinstitute/CaImAn; RRID:SCR_021152). The weighted footprints of accepted cells were used to extract fluorescence traces of the cell-specific pixels. The ΔF/F was calculated for each neuronal trace by subtracting and dividing the baseline from the raw fluorescent trace, estimated as the 30th percentile within a sliding window of 30 s. Neuronal activity was quantified based on ΔF/F traces using continuous CASCADE predictions from the global excitatory 10-Hz model (Global_EXC_10Hz_smoothing100ms) ^42^ (version 2.0; https://github.com/HelmchenLabSoftware/Cascade). Spike rate was calculated as the sum of spike probabilities divided by recording duration. To assess the relationship between neuronal activity and locomotion, recordings were divided into consecutive 1-s intervals. Locomotion speed was averaged and CASCADE predictions were summed separately for each neuron, and linear regression was performed for each neuron.

The Y-maze was divided into seven spatial regions: the central compartment and the proximal and distal halves of each of the three arms. Each arm region was further divided according to whether the animal faced towards or away from the center. Bin occupancy was calculated as the number of assigned samples divided by the sampling rate. Bins occupied for <1 s were excluded. Neurons with zero total inferred activity across the retained bins were excluded from spatial information analysis. For each neuron, the inferred firing rate in each bin was calculated by dividing the summed CASCADE predictions by bin occupancy. Spatial information per cell was calculated using the Skaggs formula, where P_i_ is the probability that the animal occupied bin i, λ_i_ is the cell’s mean firing rate in bin i and λ is the cell’s mean firing rate across all bins.

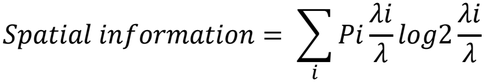

Mean and median information values were calculated across all included neurons for each recording.

#### Mouse tissue immunofluorescence

Mice were anesthetized and transcardially perfused with phosphate-buffered saline (PBS), followed by 4% paraformaldehyde (PFA). Brains were postfixed in 4% PFA for 16 h at 4°C and then stored in PBS containing 0.05% sodium azide. Coronal sections (50 µm) were cut using a vibratome (VT1200S; Leica; RRID:SCR_018453) and sections containing the regions of interest were collected. Free-floating sections were subjected to antigen retrieval in citrate buffer (pH 6.0) at 95 °C for 15 min. Sections were washed three times for 10 min in 1x PBS and blocked for 3 h at room temperature in PBS containing 5% normal goat serum (Abcam; Cat# ab7481), 5% normal donkey serum (Abcam; Cat# ab7475), 3% bovine serum albumin (BSA; Sigma Aldrich; Cat# A7030-50G), and 0.3% Triton X-100. For staining with a sheep primary antibody, 10% normal goat serum was used in place of the mixture of goat and donkey sera.

Sections were incubated for 48 h at 4°C with primary antibodies diluted in the corresponding blocking solution. Primary antibodies used for immunofluorescence included chicken anti-tyrosine hydroxylase (1:500; Abcam; Cat# ab76442; RRID:AB_1524535), sheep anti-TH (1:500; Thermo Fisher; Cat# PA1-4679; RRID:AB_561880), rabbit anti-pS129 (clone EP1536Y; 1:1000; Abcam; Cat# ab51253; RRID:AB_869973), rabbit anti-noradrenaline transporter (1:500; Abcam; Cat# ab254361; RRID:AB_3697917), guinea pig anti-TagRFP (1:1000; Cancer Tools; Cat# 155267; RRID:AB_3722728), rat anti-human α-synuclein (clone 15G7; 1:500; Enzo Life Sciences; Cat# ALX-804-258; RRID:AB_2270759), chicken anti-NeuN (1:500; Sigma-Aldrich; Cat# ABN91; RRID:AB_11205760), rabbit anti-dopamine β-hydroxylase (1:500; Abcam; Cat# ab209487; RRID:AB_2892178), and chicken anti-GFP (1:1000; Abcam; Cat# ab13970; RRID:AB_300798). The chicken and sheep anti-TH antibodies were used in separate experimental contexts: the sheep antibody was used primarily to visualize TH-positive fibers in the hippocampus, whereas the chicken antibody was used primarily to label neuronal cell bodies. Primary antibodies were combined as needed for double- or triple-immunofluorescence staining.

After primary-antibody incubation, sections were washed three times for 10 min in PBS and incubated for 2 h at room temperature with fluorophore-conjugated secondary antibodies diluted 1:500 in the corresponding blocking solution. Secondary antibodies included goat anti-guinea pig IgG Alexa Fluor™ 594 (Invitrogen; Cat# A-11076; RRID:AB_141930), goat anti-guinea pig IgG Alexa Fluor™ 555 (Invitrogen; Cat# A-21435; RRID:AB_2535856), goat anti-chicken IgY Alexa Fluor™ 488 (Invitrogen; Cat# A-11039; RRID:AB_2534096), goat anti-chicken IgY Alexa Fluor™ 555 (Invitrogen; Cat# A-21437; RRID:AB_2535858), goat anti-rat IgG Alexa Fluor™ 488 (Invitrogen; Cat# A-11006; RRID:AB_2534074), goat anti-rat IgG Alexa Fluor™ 647 (Invitrogen; Cat# A-21247; RRID:AB_141778), goat anti-rabbit IgG Alexa Fluor™ 647 (Invitrogen; Cat# A-21245; RRID:AB_2535813) and donkey anti-sheep IgG Alexa Fluor 647 (Invitrogen, Cat# A-21448, RRID:AB_2535865). Sections were washed three more times for 10 min in 1x PBS, mounted on glass slides and coverslipped using DAPI (4’,6-diamidino-2-phenylindole)-containing fluorescence mounting medium (ROTI®Mount FluorCare DAPI; Carl ROTH; Cat# HP20.1). All steps were performed protected from light. Three-dimensional images were acquired using an LSM900 confocal microscope with Airyscan 2 (Zeiss; RRID:SCR_022263), and overview images were acquired using an Axio Imager.M2 upright fluorescence microscope (Zeiss; RRID: SCR_024706).

#### Thioflavin S staining

α-synuclein aggregates were further assessed with Thioflavin S (Sigma-Aldrich; Cat# T1892-25G). After immunofluorescence labeling, sections were washed in 1x PBS (3 × 10 min) and incubated in 50% ethanol for 1-2 min, then stained for 8 min at room temperature in freshly prepared 0.01% ThS solution in 50% ethanol.

Sections were differentiated in 50% ethanol for 1 min to reduce background fluorescence, washed in 1x PBS (3 × 10 min), mounted on glass slides and coverslipped using DAPI-containing fluorescence mounting medium as described above. All steps were performed protected from light.

#### Quantification of NET and mKate2 fiber density

Images were acquired with a 10× objective as 8-bit z-stacks spanning a nominal 25 µm (10 slices, z-step 2.58 µm, XY field of view 638.9 × 638.9 µm, 2048 × 2048 pixels). Three sections from the same brain region were selected per animal at consistent rostrocaudal levels. NET- or mKate2-positive fiber density was quantified on maximum-intensity projections as the percentage of area occupied by positive fibers using ImageJ (Fiji; ImageJ version 1.54p; Fiji project (fiji.sc); RRID:SCR_002285). Brightness and contrast were adjusted for each image according to staining intensity, and an image-specific threshold was used to calculate fiber area. Values from three sections per animal were averaged to yield one biological replicate per animal.

#### Quantification of LC neurons, and transduction rate and pS129 immunoreactivity

Images were acquired with a 10x objective as 8-bit z-stacks spanning a nominal 25 µm (10 slices, z-step 2.58 µm, XY field of view 638.9 x 638.9 µm, 2048 x 2048 pixels). A larger field of view (approximately 1086 x 1086 µm, 3481 x 3482 pixels) was used when needed to capture the entire LC profile. Three z-stacks were acquired per hemisphere at different rostrocaudal levels of the LC. TH- and mKate2-positive cells were counted manually using Cell Counter in Fiji on separate maximum-intensity projections of the two channels. For each mouse, the LC cell number was calculated as the mean TH-positive cell number across all six images and the transduction rate was calculated as the mean mKate2-positive cell count divided by the mean TH-positive cell count multiplied by 100. For pS129 quantification, human αSyn-positive cells with and without somatic pS129 immunoreactivity were counted manually in the LC of A53T mice. For each mouse, cell counts were pooled across one or two sections, and the percentage of pS129-positive cells was calculated as the number of human αSyn/pS129 double-positive cells divided by the total number of human αSyn-positive cells multiplied by 100.

#### Quantification of TH and DBH fiber density and intensity

Images of the hippocampal CA1 region were acquired with a 20× objective as 8-bit z-stacks spanning a nominal 10 µm (15 slices, z-step 0.68 µm, XY field of view 319.45 × 319.45 µm, 2048 × 2048 pixels). Three sections spanning CA1 were selected per animal at consistent rostrocaudal levels. TH- or DBH-positive fiber density was quantified on maximum-intensity projections as the percentage of area occupied by positive fibers using ImageJ (Fiji; ImageJ version 1.54p; Fiji project (fiji.sc); RRID:SCR_002285). Brightness and contrast were adjusted for each image according to staining intensity, and an image-specific threshold was used to calculate fiber area.

To assess whether AAV-mediated α-synuclein expression altered TH or DBH levels within transduced fibers, mKate2-positive fibers were segmented using the Surface tool in Imaris (version 9.8.2; Bitplane; RRID:SCR_007370). Mean TH and DBH fluorescence intensities were measured separately from three sections and averaged to obtain one value per animal.

#### HPLC quantification of dopamine and noradrenaline

Dopamine and noradrenaline levels in mouse hippocampus were quantified by high-performance liquid chromatography (HPLC). Following euthanasia, brains were rapidly removed and bilateral hippocampi were dissected on ice. For each biological replicate, bilateral hippocampi were pooled in 700 μL of ice-cold extraction buffer containing 0.5 mM EDTA, 100 mM perchloric acid and 50 ng/mL 3,4-dihydroxybenzylamine (DHBA), then sonicated on ice for 5 min at 20% amplitude to achieve tissue homogenization and monoamine extraction. Lysates were subsequently clarified by ultracentrifugation at 40,000 rpm for 15 min at 4°C. Following centrifugation, the supernatant was carefully collected and distributed into two tubes for HPLC analysis.

Dopamine and noradrenaline were measured by reversed-phase HPLC coupled with electrochemical detection (RP-HPLC-ECD). A 20 µl aliquot of each extract was injected into a Shimadzu HPLC system equipped with a ProntoSIL 120-3-C18 AQ column (150 x 4.0 mm, 3.0 µm particle size; Bischoff Chromatography). The mobile phase consisted of 7.54 g/l anhydrous sodium acetate, 7.28 g/l citric acid, 0.057 g/l EDTA, 0.114 g/l sodium 1-octanesulfonate, 2 mM potassium chloride and 8% methanol. It was adjusted to pH 4.3 and delivered at 0.8 ml/min. Analytes were detected with a DECADE Lite electrochemical detector (Antec Scientific) at a cell potential of 0.5 V. Dopamine and noradrenaline concentrations were quantified using compound-specific calibration curves.

#### Tissue collection and homogenate preparation for SAA and Western blotting

A separate cohort of *Dbh*(Cre) mice was used for seed amplification assay (SAA) and Western blot analysis. 3 months after LC injection, mice were euthanized and the brain was dissected. The cerebellum was removed, the hindbrain was collected to include the LC while minimizing surrounding tissue and both hippocampi were dissected from the same mice. Tissue was snap-frozen in liquid nitrogen and stored at −80°C. Brain homogenates were prepared by adding 1 mL PBS containing 1 × protease inhibitor (cOmplete Protease Inhibitor Cocktail; Roche Diagnostics; Cat# 11836145001) and 1 × phosphatase inhibitor (PhosSTOP; Roche Diagnostics; Cat# 04906837001) to each sample, followed by homogenization using a Precellys Evolution Tissue Homogenizer (Bertin Technologies; Cat# P000062-PEVO0-A) in ceramic bead tubes for 1 min at 6,500 rpm. Homogenates were precleared by centrifugation at 10,000 × g for 10 min at room temperature. Total protein concentrations in the supernatants were determined by bicinchoninic acid (BCA) assay. The supernatants were aliquoted for SAA or Western blot analysis.

#### Seed amplification assay

For each animal and brain region, the total protein concentration of the supernatant aliquot used for SAA was adjusted to 1 mg/ml. The resulting sample was then diluted 1:100 before addition to the reaction. Sample handling and plate setup were performed in a fume hood. The work surface and the exterior of reagent containers were wiped with 1% SDS before plate setup. Clear-bottom 96-well plates were preloaded with six glass beads using a bead dispenser. Each 100-µl reaction contained 0.07 mg/mL recombinant human α-synuclein (Priavoid GmbH), 8 µM thioflavin T (ThT; Thermo Scientific Chemicals), reaction buffer and an aliquot of the diluted sample. Each sample was assayed in quadruplicate. Plates were sealed with transparent film and incubated at 37°C in a FLUOstar Omega microplate reader (BMG Labtech; RRID:SCR_025024) with intermittent shaking. ThT fluorescence was measured every 20 min for up to 120 h (excitation 448 nm, emission 482 nm). All technical replicate fluorescence time courses were inspected for abrupt changes between consecutive readings and excluded when observed. At each time point, fluorescence was averaged across technical replicates for each animal.

#### Western blotting

Brain homogenate aliquots were mixed with 4x Laemmli Sample Buffer (Bio-Rad, Cat# 1610747) and dithiothreitol (DTT, Thermo Scientific, Cat# A39255) buffer and heated at 95°C for 5 min. Equal amounts of protein were separated by SDS-PAGE using a Spectra Multicolor Broad Range Protein Ladder (Thermo Scientific; Cat# 26619) and transferred to Immobilon-P PVDF membranes (Millipore; Cat# IPVH00010) using Bio-Rad equipment. Membranes were pretreated with 0.4% paraformaldehyde for 30 min at room temperature, blocked in EveryBlot Blocking Buffer (Bio-Rad, Cat# 12010020), and incubated overnight at 4°C with monoclonal rabbit anti-α-synuclein antibody (MJFR1; 1:10,000; Abcam; Cat# ab138501; RRID:AB_2537217). After incubation with HRP-conjugated anti-rabbit IgG (1:5,000; Cell Signaling Technology; Cat# 7074; RRID:AB_2099233), α-synuclein bands were detected with SuperSignal West Atto Ultimate Sensitivity Substrate (Thermo Scientific, Cat# A38554). Membranes were then stripped and reprobed with a mouse monoclonal anti-α-tubulin antibody (1E4C11, 1:50,000, Proteintech, Cat# 66031-1-Ig, RRID:AB_11042766) as a loading control, followed by HRP-conjugated anti-mouse IgG (1:2500, Cell Signaling Technology, Cat# 7076, RRID:AB_330924). α-Tubulin bands were detected using Clarity Western ECL Substrate (Bio-Rad, Cat# 1705061). Both targets were imaged on a ChemiDoc MP Imaging System (Bio-Rad, RRID:SCR_019037). Background-corrected band intensities (adjusted volume) were normalized to the corresponding α-tubulin signal from the same sample and used as a loading control. α-Tubulin levels were comparable between experimental groups.

#### TRAP

A subset of *Dbh*(Cre) mice received stereotaxic LC injections of a 1:1 mixture of AAV-FLEX-EGFPL10a (Addgene, cat. no. 98747-AAVrg, RRID:Addgene_98747) and either AAV-A53T or AAV-mKate2 using the coordinates described above. Three months after injection, the posterior brain containing the LC was rapidly dissected and snap-frozen.

TRAP was performed, as described^40^, with modifications. LC-containing tissue was homogenized in ice-cold buffer containing cycloheximide and RNase inhibitors. A 10% aliquot of the clarified lysate was retained as regional input, and eGFP-L10a-tagged ribosomes were immunopurified using anti-GFP antibodies (clones 19C8 and 19F7) coupled to magnetic beads. After high-salt washes, RNA was purified using the RNeasy Plus Micro Kit (Qiagen). Strand-specific libraries were prepared using the SMART-Seq Stranded Kit (Takara Bio, cat. no. 634444) and sequenced in paired-end mode on an Illumina platform.

Sequencing reads were processed with nf-core/rnaseq^70^ (version 3.26.0; https://github.com/nf-core/rnaseq) using STAR and Salmon against GRCm39 with GENCODE M38 annotation and custom transgene sequences. For principal component analysis (PCA), the TRAP and regional input libraries were normalized jointly after excluding transgene rows and filtering low-expression genes by fraction. The 1,000 genes with the highest variance in trimmed mean of M-values (TMM)-normalized log2 counts per million (prior count 2) were centered across libraries and analyzed by PCA without scaling. Differential abundance in TRAP and regional input was analyzed separately with robust edgeR quasi-likelihood models, with sex and isolation batch included as covariates. Transgene rows were excluded before expression filtering and TMM normalization of length-scaled gene counts. For gene-set testing, we used limma cameraPR to compare 12 curated sets against the TRAP gene ranking by signed −log10 p-value, with an intergene correlation of 0.01. Benjamini-Hochberg correction was applied separately across genes and across sets. For each mouse, the *Dbh* index was calculated as log2(TPM + 1) for *Dbh* minus the mean of the same quantity for *Th*, *Ddc* and *Slc18a2*. The group difference in this index was tested in a linear model including sex and isolation batch.

#### Human tissue immunofluorescence and axon quantification

Sections encompassing the hippocampal region were mounted on uncoated glass slides. Slides were deparaffinized in the oven at 60°C for 90 min, cleared in xylene and rehydrated through a graded ethanol series (100%, 96%, 90%, 70%, 50% and 30%), followed by a brief rinse in PBS. Heat-induced epitope retrieval was performed in 10 mM sodium citrate buffer (pH 6.0) at 95°C for 1 h. After cooling to room temperature for 20 min and washing in PBS, autofluorescence was quenched by incubating sections for 45 min in a quenching solution (0.8 ml 1 M NaOH, 6 ml 33% H₂O₂, and 33.2 ml 1X PBS), while positioned between two light sources (LED therapy lights, model JSK-18; Sakobs). Sections were blocked for 1 h in PBS containing 5% donkey serum (Abcam; Cat# ab7475), 2% BSA (Sigma Aldrich; Cat# A7030-50G), and 0.3% Triton X-100. Primary antibodies were diluted in a 1:1 mixture of blocking buffer and PBS and applied for 24 h at 4°C. Primary antibodies used for human immunofluorescence were sheep polyclonal anti-tyrosine hydroxylase (1:300; Thermo Fisher; Cat# PA1-4679; RRID:AB_561880) and rabbit anti-dopamine β-hydroxylase (clone EPR20385; 1:500; Abcam; Cat# ab209487; RRID:AB_2892178). After 3 x 5 min PBS washes, sections were incubated with fluorophore-conjugated secondary antibodies for 2 h at room temperature, protected from light. Secondary antibodies included donkey anti-rabbit IgG Alexa Fluor™ 647 (1:500; Invitrogen; Cat# A31573; RRID:AB_2536183), and donkey anti-sheep IgG Alexa Fluor™ 555 (1:500; Invitrogen; Cat# A21436; RRID:AB_2535857). Following 3 x 5 min PBS washes, slides were air-dried and coverslipped using DAPI-containing fluorescence mounting medium (ROTI®Mount FluorCare DAPI; Carl ROTH; Cat# HP20.1).

Slides were imaged using a ZEISS LSM 900 with Airyscan 2 (Zeiss; RRID:SCR_022263) and a 20× objective in the TH, DBH, and DAPI channels. The region between the dentate gyrus and the inferior (temporal) horn of the lateral ventricle was acquired as a tiled acquisition with a single optical section. Autofocus was used throughout acquisition and laser settings and acquisition parameters were held constant across images from the same staining batch.

Images were analysed in QuPath^71^ (version 0.6.0; University of Edinburgh; RRID:SCR_018257). LC axons were manually annotated based on DBH positivity after double-positivity was verified in representative images. Axons ≥5 µm long were included to reduce contributions from fragmented or noise-associated signal. Annotated axons and analysed regions were exported and quantified by a custom Python script that calculated axon density per analysed area and generated overlays for quality control.

#### Human [^18^F]FDG PET imaging and analysis

Brain [^18^F]FDG PET imaging was performed in the participants described above. The mean injected activity was 150.1 ± 13.4 MBq. PET examinations were performed using either a Biograph mCT or a Biograph 64 PET/CT scanner (Siemens Healthineers, Erlangen, Germany). Static emission images acquired between 30 and 50 min post-injection were used for analysis.

Image preprocessing was performed using PMOD (PMOD Technologies; RRID:SCR_016547), following previously established procedures for human cerebral [^18^F]FDG PET analysis^72^. PET images were spatially normalized to a standardized [^18^F]FDG PET brain template and intensity-normalized to cerebellar uptake to generate standardized uptake value ratio (SUVR) images. Group-averaged SUVR images were calculated for RBD patients and healthy controls. Relative differences in regional glucose metabolism were expressed as percentage changes between group-averaged SUVR images, calculated as [(SUVR_RBD_ - SUVR_controls_)/SUVR_controls_] × 100. A whole-brain mask was applied for anatomical restriction of the visualization. For regional quantification, individual SUVR values were extracted from a predefined hippocampal volume of interest (VOI; 5.14 mL).

### QUANTIFICATION AND STATISTICAL ANALYSIS

Non-sequencing data were analyzed blinded to experimental group using GraphPad Prism (version 10.6.1; GraphPad Software; RRID:SCR_002798). Data are presented as mean ± standard error of the mean (SEM) and statistical significance was defined as p < 0.05. Sample size (n), the definition of n, and inclusion and exclusion criteria for each experiment are reported in the figure legends. Blinding was maintained during quantitative analyses. Parametric-test assumptions were assessed when applicable. Unless otherwise indicated, two-group comparisons were performed using an unpaired Welch’s t test.

### KEY RESOURCES TABLE

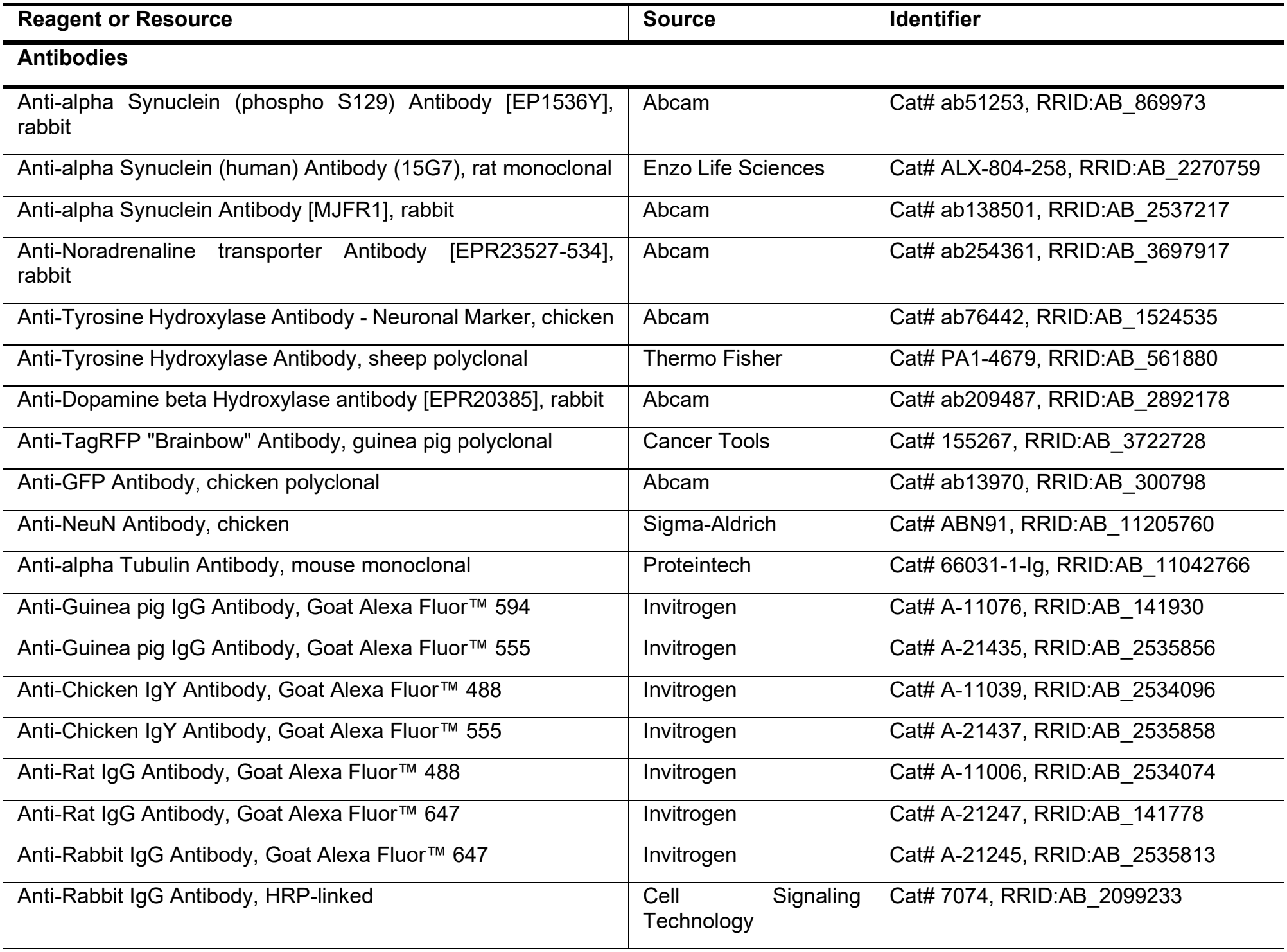
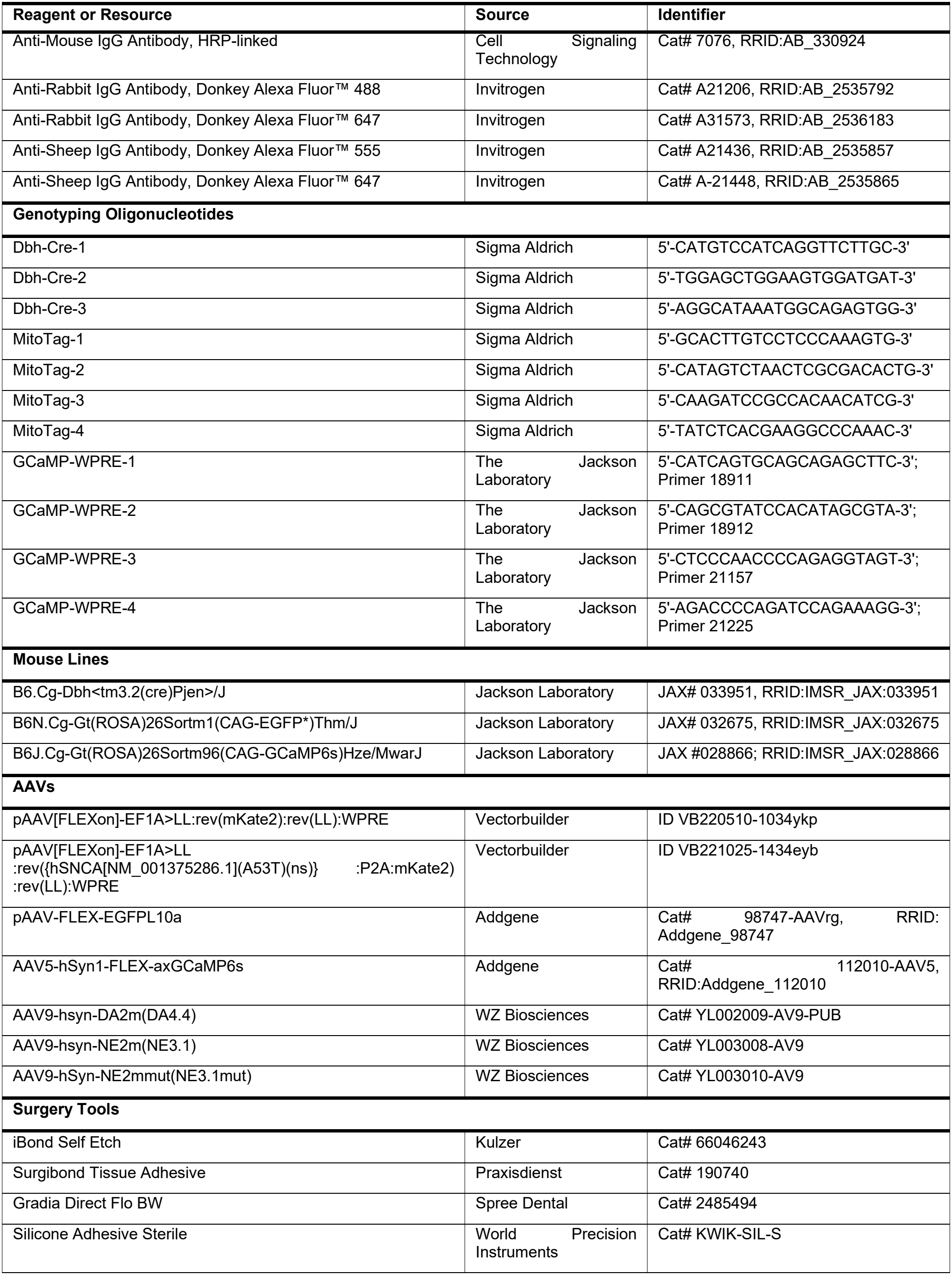
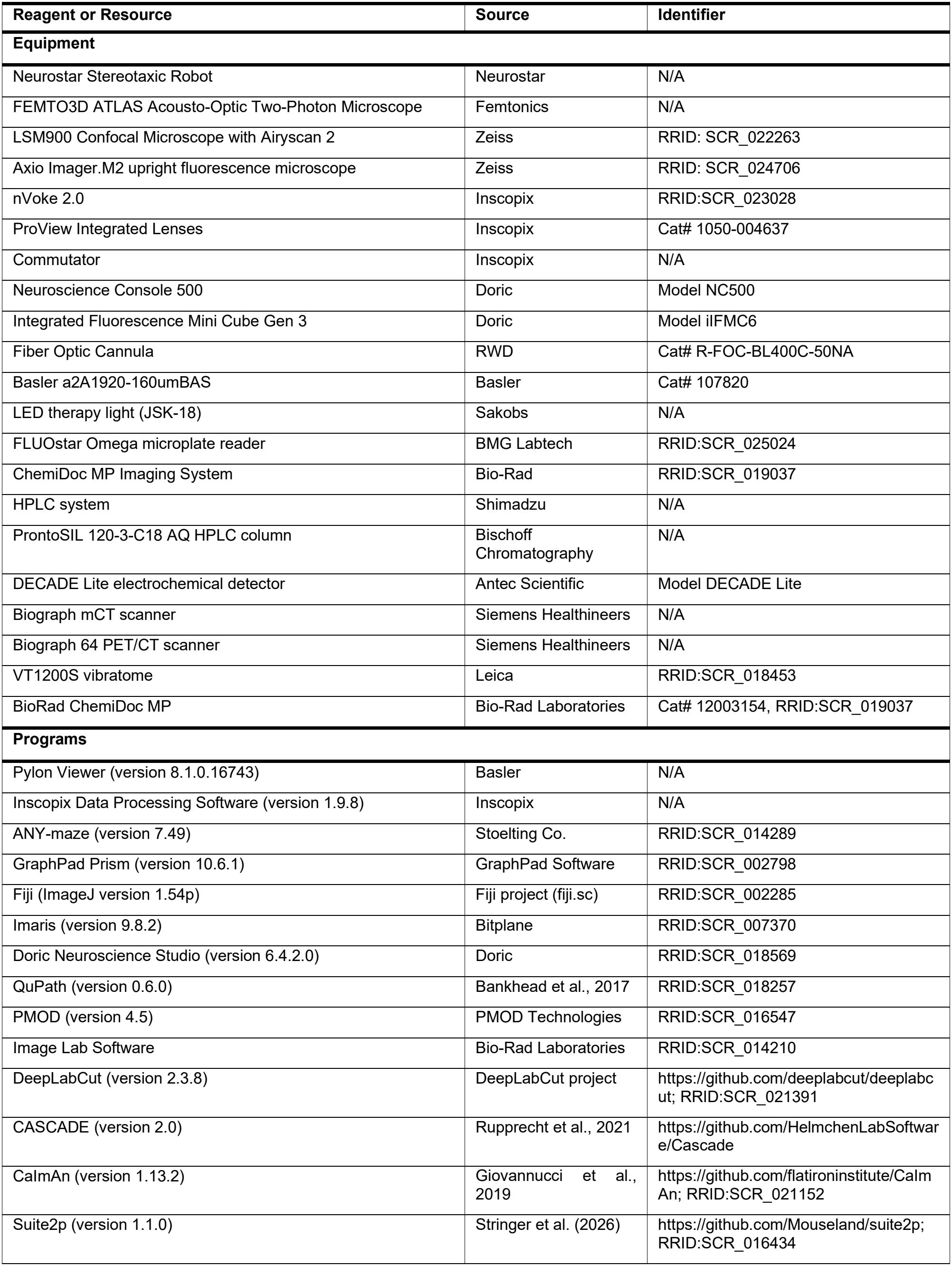
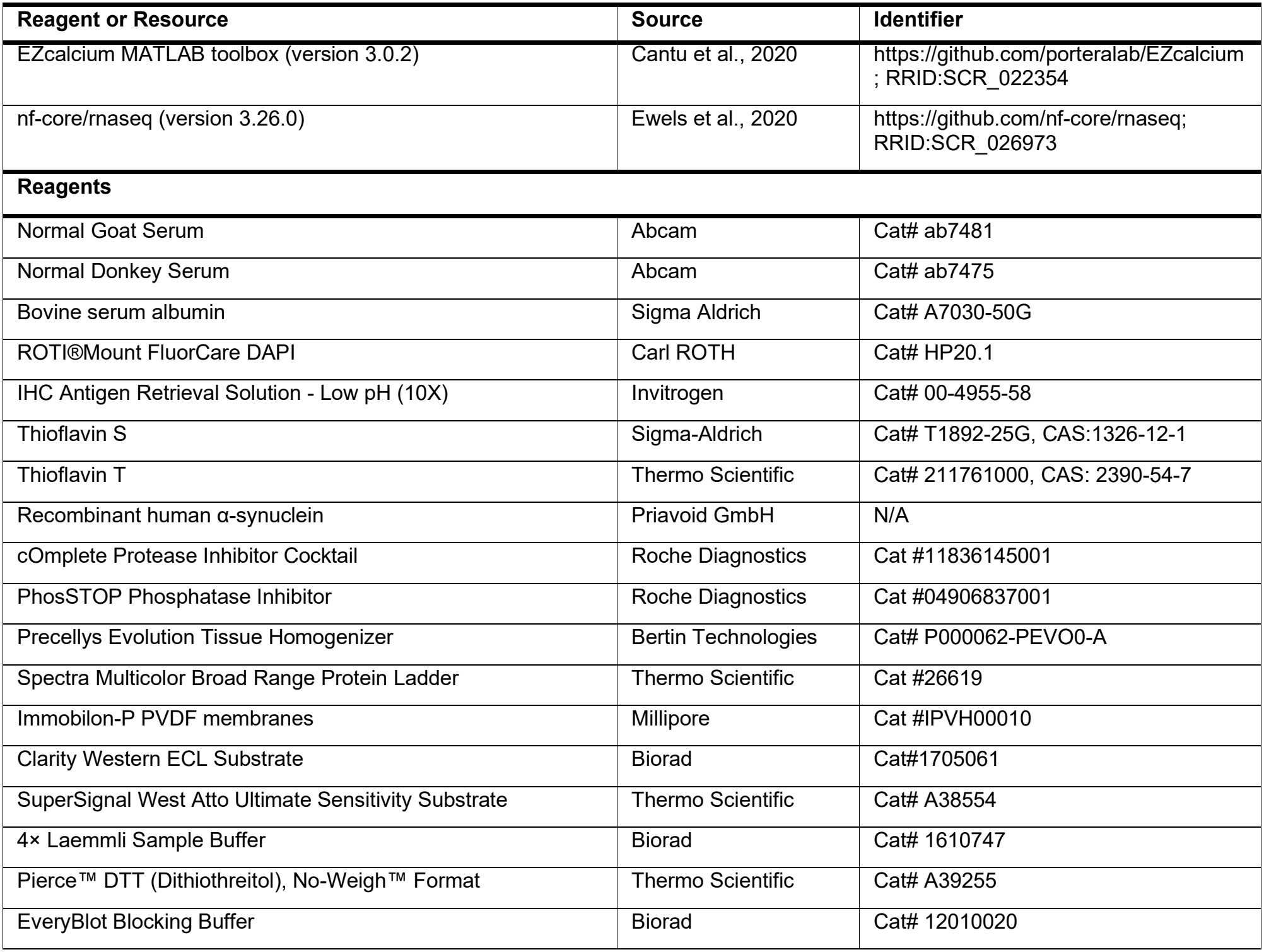

