## Supplementary material for "Locus coeruleus α-synuclein pathology impairs spatial encoding via hippocampal catecholamine imbalance": Document S1. Figures S1-S7

### **Figure S1.** Transduction efficiency and LC α-synuclein pathology

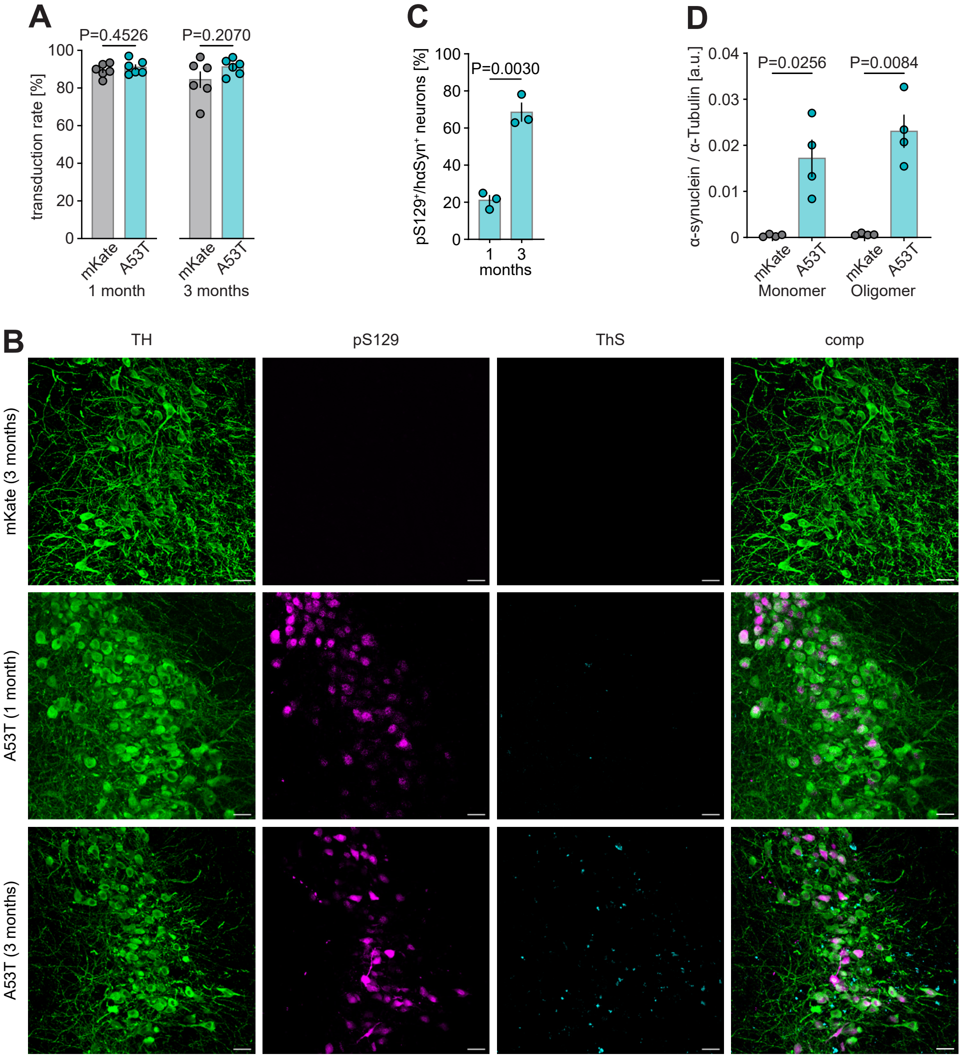



**(A)** Transduction efficiency in the locus coeruleus (LC) at 1 and 3 months after injection ($p = 0.4526$ and $p = 0.2070$, respectively). $n = 6$ animals per group at each time point.

**(B)** Representative fluorescence images of the LC in mKate and A53T mice at 1 and 3 months after injection. Green, tyrosine hydroxylase (TH); magenta, phosphorylated serine 129 (pS129); cyan, Thioflavin S (ThS). Scale bars, 25 µm.

**(C)** Percentage of LC neurons in A53T animals that are double-positive for pS129 and human α-synuclein (hαSyn) at 1 and 3 months after injection ($p = 0.0030$). $n = 3$ A53T animals per time point.

**(D)** α-synuclein band intensities at approximately 18 and 54 kDa, normalized to α-tubulin ($p = 0.0256$ and $p = 0.0084$, respectively). $n = 4$ animals per group.

### **Figure S2.** Behavioral characterization at 1 and 3 months after injection

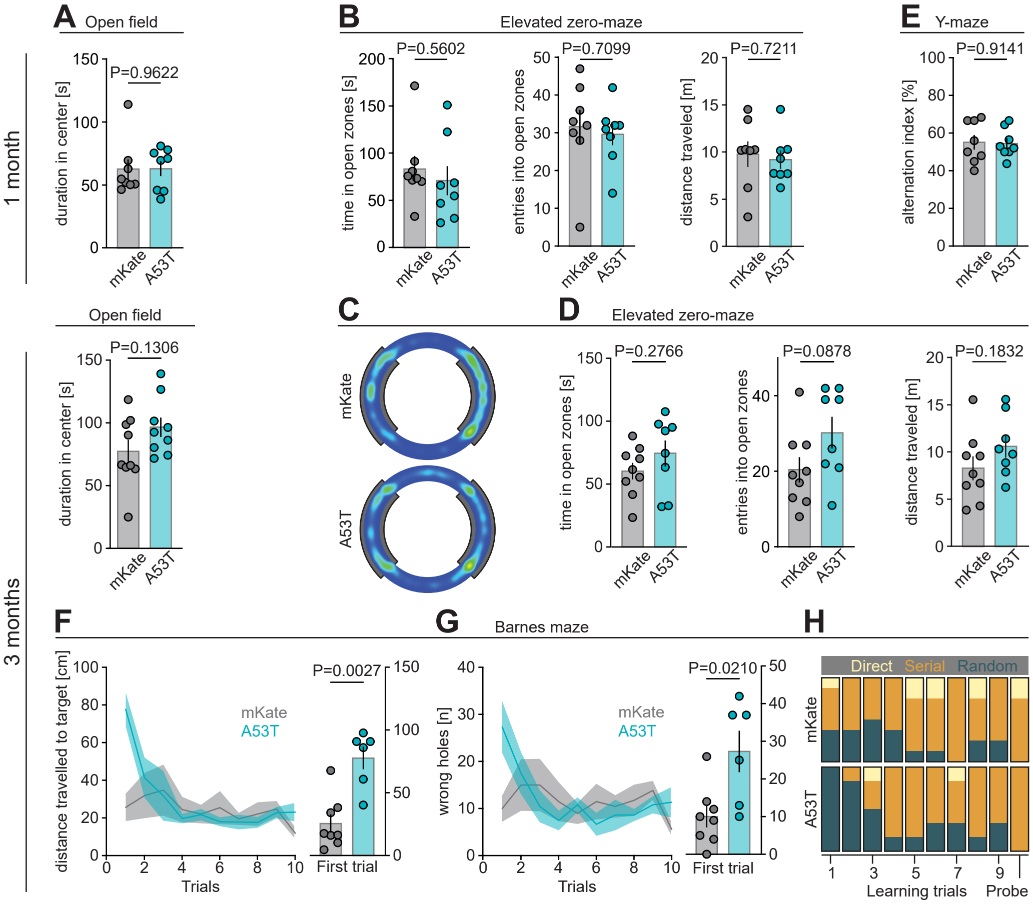


**(A)** Time spent in the center of the open-field arena 1 month (top; $p = 0.9622$; $n = 8$ animals per group) and 3 months after injection (bottom; $p = 0.1306$; $n = 9$ animals per group).

**(B)** Elevated zero-maze behavior 1 month after injection: time in open zones (left; $p = 0.5602$), entries into open zones (middle; $p = 0.7099$) and total distance traveled (right; $p = 0.7211$). $n = 8$ animals per group.

**(C)** Representative elevated zero-maze occupancy maps 3 months after injection for mKate and A53T animals.

**(D)** Corresponding elevated zero-maze measures 3 months after injection: time in open zones ($p = 0.2766$), entries into open zones ($p = 0.0878$) and total distance traveled ($p = 0.1832$). $n = 9$ mKate and 8 A53T animals.

**(E)** Y-maze spontaneous alternation index 1 month after injection ($p = 0.9141$). $n = 8$ animals per group.

**(F)** Distance traveled before entering the Barnes maze target hole during training trials 1-9 and probe trial (10) at 3 months after injection (left), with the between-group comparison for trial 1 (right; $p = 0.0027$).

**(G)** Number of incorrect holes visited before entering the target hole at 3 months after injection (left), with the between-group comparison for trial 1 (right; $p = 0.0210$).

**(H)** Distribution of direct, serial and random search strategies during Barnes maze training and the probe trial.

For (F)-(H), $n = 8$ mKate and 6 A53T animals.

### **Figure S3.** Regional NET immunoreactivity and its relationship to LC cell number

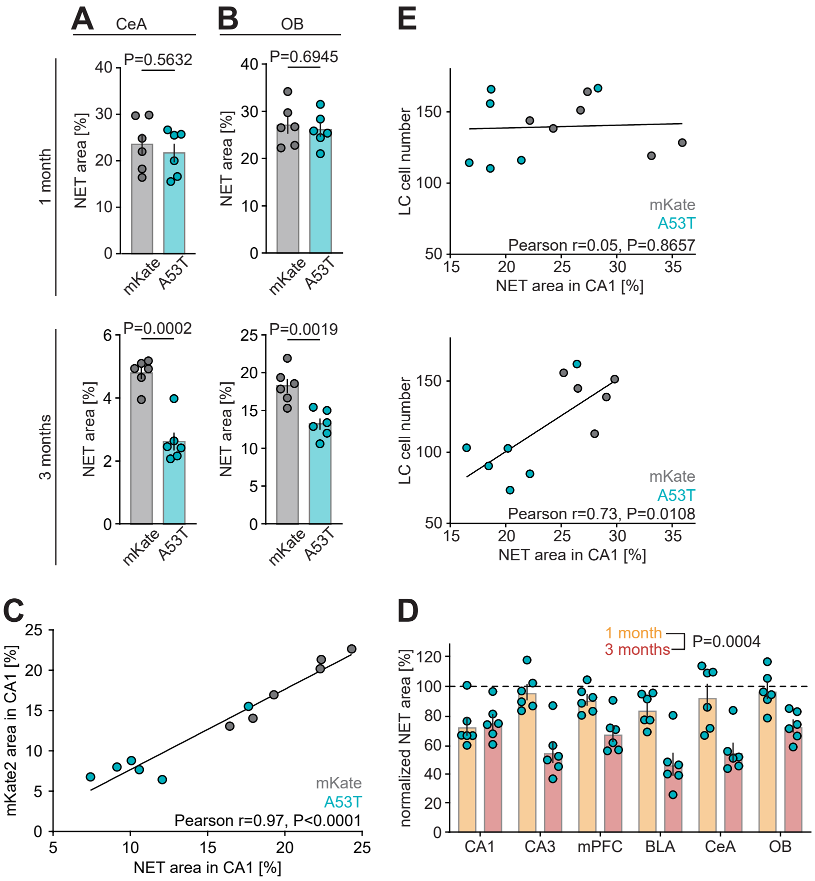


**(A)** Noradrenaline transporter (NET)-immunoreactive area in the central amygdala (CeA) of mKate and A53T mice at 1 month (top; $p = 0.5632$) and 3 months (bottom; $p = 0.0002$) after injection.

**(B)** NET-immunoreactive area in the olfactory bulb (OB) at 1 month (top; $p = 0.6945$) and 3 months (bottom; $p = 0.0019$) after injection.

**(C)** Linear regression relating mKate2- and NET-positive immunoreactive area in hippocampal CA1 at 3 months after injection ($n = 12$, $r = 0.97$, $F(1,10) = 163.8$, $p < 0.0001$).

**(D)** NET-immunoreactive area in hippocampal CA1 and CA3, medial prefrontal cortex (mPFC), basolateral amygdala (BLA), CeA and OB of A53T mice, normalized to mKate values. Two-way repeated measures ANOVA: time point, $F(1,10) = 26.398$, $p = 0.0004$; brain region, $F(2.81,28.07) = 3.386$, $p = 0.0343$; time point x brain region interaction, $F(2.81,28.07) = 5.373$, $p = 0.0055$.

For (A)-(D), $n = 6$ per group per time point per brain region.

**(E)** Linear regression relating locus coeruleus (LC) cell number and CA1 NET-immunoreactive area at 1 month (top; $n = 12$, $r = 0.05$, $F(1,10) = 0.03$, $p = 0.8657$; $n = 6$ animals per group) and 3 months (bottom; $n = 11$, $r = 0.73$, $F(1,9) = 10.25$, $p = 0.0108$; $n = 5$ mKate and 6 A53T animals) after injection.

### **Figure S4.** Spontaneous LC axonal activity, CA1 axonal markers and catecholamine sensor controls

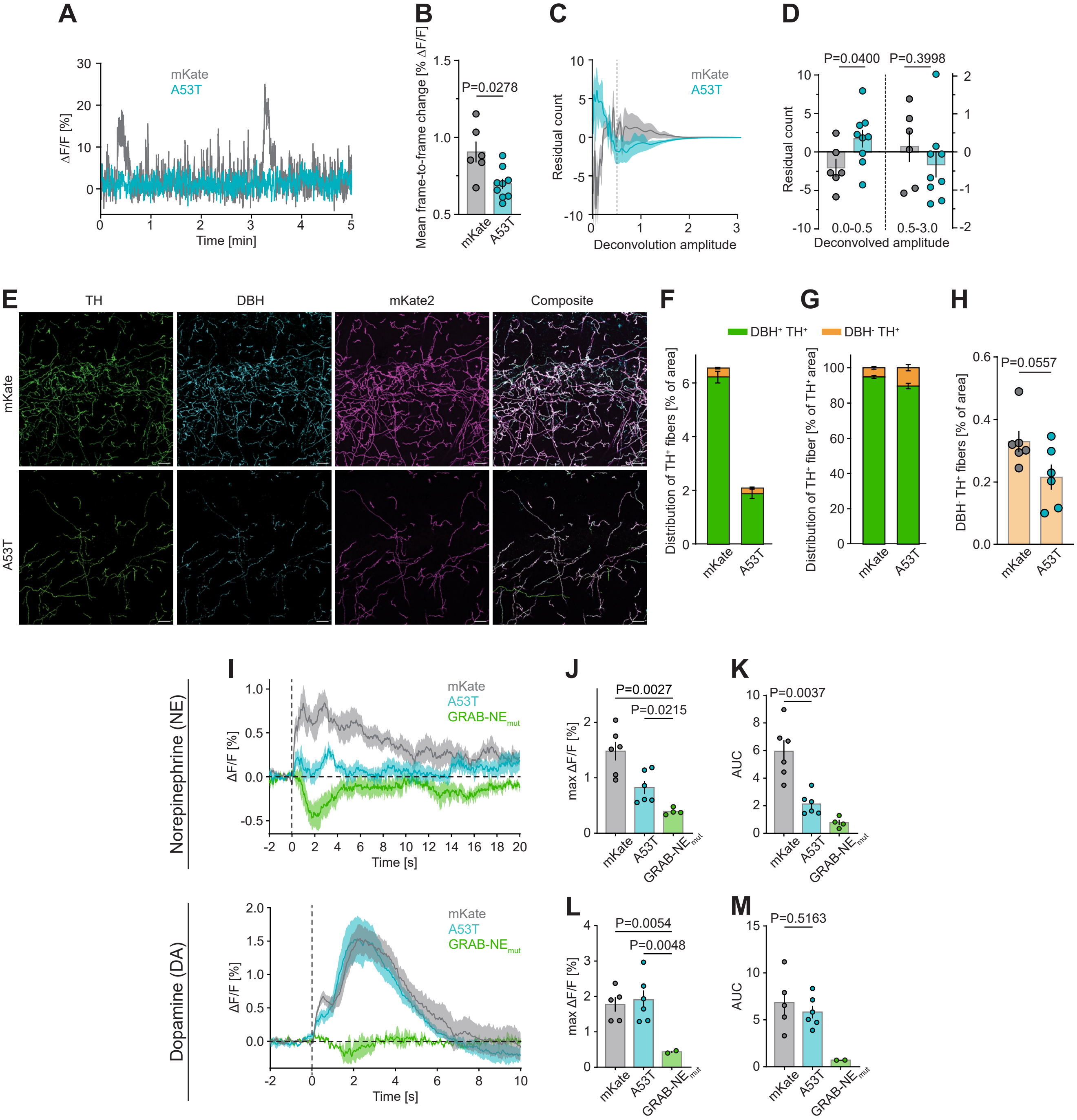

### Figure S4 legend

**(A)** Representative fluorescence traces from locus coeruleus (LC) axons expressing axGCaMP6s in hippocampal CA1 of mKate (gray) and A53T (cyan) animals during recording without external stimulation 3 months after injection.

**(B)** Mean frame-to-frame change in axonal fluorescence during recordings without external stimulation ($p = 0.0278$).

**(C)** Distribution of residual counts across deconvolved fluorescence amplitudes during recordings without external stimulation. The dashed line separates smaller and larger amplitudes.

**(D)** Residual counts of smaller and larger deconvolved amplitudes ($p = 0.0400$ and $p = 0.3998$, respectively).

For (B)-(D), $n = 6$ mKate and 9 A53T axons.

**(E)** Representative CA1 immunofluorescence images for mKate and A53T mice. Green, tyrosine hydroxylase (TH); cyan, dopamine β-hydroxylase (DBH); magenta, mKate2. Scale bars, 25 μm.

**(F)** Area fraction of CA1 occupied by DBH+/TH+ and DBH-/TH+ immunoreactivity in mKate and A53T mice at 3 months after injection.

**(G)** Percentage of the TH+ immunoreactivity area in CA1 occupied by DBH+ and DBH- immunoreactivity in mKate and A53T mice 3 months after injection.

**(H)** Quantification of DBH-/TH+ immunoreactive area fraction in CA1 ($p = 0.0557$).

For (F)-(H), $n = 6$ animals per group.

**(I)** Mean CA1 fluorescence responses ($\Delta F/F$) aligned to foot shock onset (0 s, dashed lines) in mKate, A53T and mutated noradrenaline-sensor (GRAB-NEmut) groups, shown for the noradrenaline- (top) and dopamine-sensor (bottom) cohorts.

**(J)** Peak fluorescence responses in the noradrenaline-sensor cohort. Welch’s one-way ANOVA: $W(2,7.270) = 23.62$, $p = 0.0007$; Dunnett’s T3 multiple comparison test: GRAB-NEmut vs. mKate, $p = 0.0027$; GRAB-NEmut vs. A53T, $p = 0.0215$.

**(K)** Area under the curve (AUC) in the noradrenaline-sensor cohort between mKate and A53T animals ($p = 0.0037$).

**(L)** Peak fluorescence responses in the dopamine-sensor cohort. Welch’s one-way ANOVA: $W(2,6.177) = 32.09$, $p = 0.0005$; Dunnett’s T3 multiple comparison test: GRAB-NEmut vs. mKate, $p = 0.0054$; GRAB-NEmut vs. A53T, $p = 0.0048$.

**(M)** AUC in the dopamine-sensor cohort comparing mKate and A53T animals ($p = 0.5163$).

For the noradrenaline-sensor cohort in (I)-(K), $n = 4$ GRAB-NEmut, 6 animals each in the mKate and A53T groups. For the dopamine-sensor cohort in (I), (L) and (M), $n = 2$ GRAB-NEmut, 5 mKate and 6 A53T animals.

### **Figure S5.** TH and DBH intensity in reconstructed mKate-positive axons in CA1

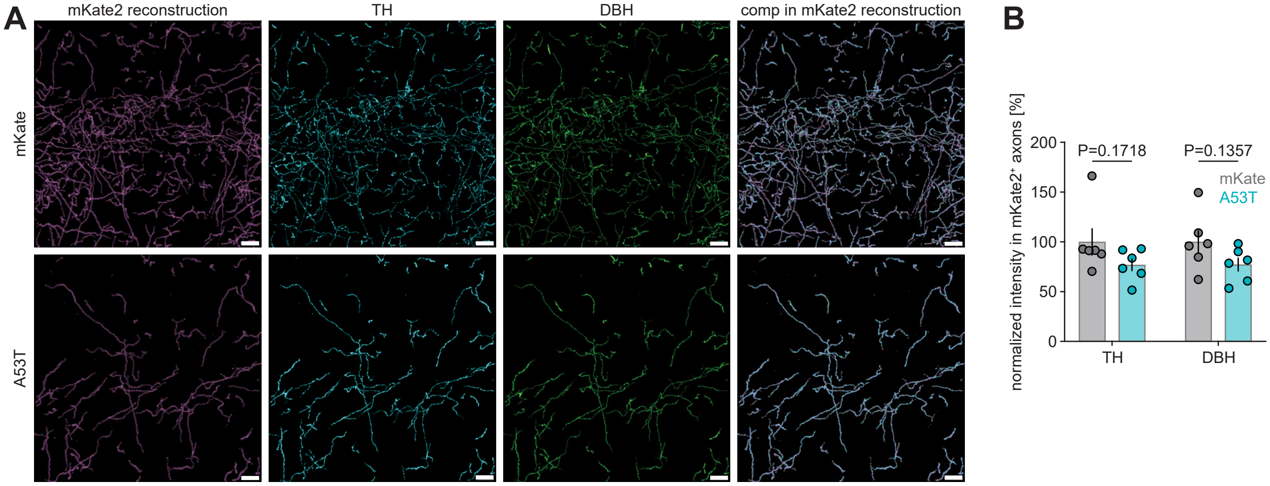


**(A)** Representative reconstructed mKate2+ axon in CA1 with tyrosine hydroxylase (TH) and dopamine β-hydroxylase (DBH) immunoreactivity within the mKate2 frame. Scale bars, 25 µm.

(**B)** Intensity of TH (left; $p = 0.1718$) and DBH (right; $p = 0.1357$) immunoreactivity within reconstructed mKate2+ axons in CA1, normalized to mKate animals’ mean. n = 6 animals per group and protein.

### **Figure S6.** CA1 recording yield, locomotion and spatial information across individual mice

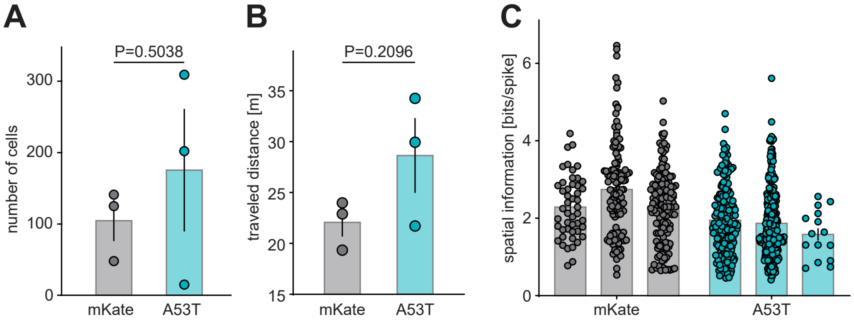


**(A)** Number of neurons included in the hippocampal miniscope analysis ($p = 0.5038$).
**(B)** Total distance traveled during 10 min of Y-maze exploration ($p = 0.2096$).
**(C)** Spatial information (SI) values for individual neurons during Y-maze exploration from each animal**.**

### **Figure S7.** Characteristics of human tissue donors

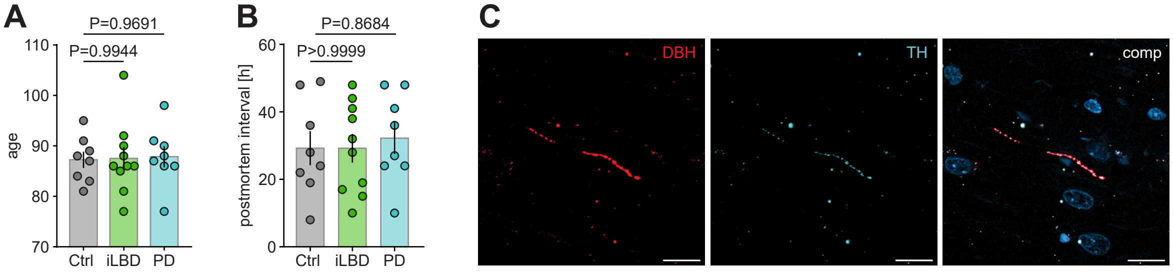


**(A)** Age distribution of control (Ctrl), incidental Lewy body disease (iLBD) and Parkinson’s disease (PD) tissue donors. One-way ANOVA: $F(2,23) = 0.0214$, $p = 0.9789$; Dunnett’s multiple comparison test: Ctrl vs. iLBD, $p = 0.9944$; Ctrl vs. PD, $p = 0.9691$.

**(B)** Postmortem intervals across donor groups. One-way ANOVA: $F(2,23) = 0.0098$, $p = 0.9902$; Dunnett’s multiple comparison test: Ctrl vs. iLBD, $p > 0.9999$; Ctrl vs. PD, $p = 0.8684$.

For (A) and (B), n = 8 Ctrl, 10 iLBD and 8 PD donors.

**(C)** Representative human postmortem CA1 immunofluorescence images. Red, dopamine β-hydroxylase (DBH); cyan = tyrosine hydroxylase (TH); blue = DAPI. Scale bar, 20 µm.
