## Supplementary material for "Locus coeruleus α-synuclein pathology impairs spatial encoding via hippocampal catecholamine imbalance": Document S2. Tables S1 and S2

**Table S1.** Demographic and neuropathological characteristics of human tissue donors, related to STAR Methods

| Group | ID | Age | Sex | CoD | PMI | NPD | αSyn | Tau | Aβ |
|---|---|---|---|---|---|---|---|---|---|
| iLBD | PDC007 | 104 | F | | 10 | | 6 | 2 | |
| PD | PD1145 | 98 | F | BP, PD, congestive heart failure | 36 | LBDN | 6 | 4 | 4 |
| Ctrl | PDC068 | 95 | F | | 28 | | | | |
| iLBD | PDC018 | 81 | F | | 48 | | 5 | 2 | |
| Ctrl | PDC032 | 81 | F | aging, small infarct putamen | 19 | | | | |
| iLBD | PDC043 | 86 | F | | 17 | | 4 | 1 | |
| iLBD | PDC064 | 86 | F | | 19 | | 3 | | |
| PD | PD0777 | 86 | F | PD | 41 | LBDL | 6 | 2 | |
| Ctrl | PDC095 | 87 | F | old age | 48 | | | | |
| iLBD | PDC082 | 77 | F | | 28 | | 3 | 2 | 3 |
| PD | PD0713 | 77 | F | end stage PD | 48 | | 5 | 5 | 1 |
| iLBD | PDC148 | 92 | F | breast cancer, heart failure | 32 | | 2 | 2 | 0 |
| PD | PD1144 | 90 | F | PD | 24 | LBDN | 6 | 2 | 2 |
| Ctrl | PDC136 | 91 | F | malignancy of unknown origin | 24 | | | | |
| iLBD | PDC166 | 88 | M | oesophageal cancer | 41 | | 3 | 2 | 0 |
| PD | PD1004 | 87 | M | PD | 27 | LBDN | 6 | 1 | 0 |
| Ctrl | PDC164 | 88 | M | chronic alcoholic liver disease | 36 | | | | |
| iLBD | PDC177 | 90 | F | pneumonia, age-related frailty, atrial fibrillation, heart failure | 44 | | 2 | 2 | 1 |
| PD | PD1167 | 91 | F | dementia in PD, heart failure | 10 | LBDN | 5 | 1 | 0 |
| Ctrl | PDC053 | 89 | F | | 22 | | | | |
| iLBD | PD0468 | 86 | F | left ventricular failure, chest infection | 38 | LBDBS | 2 | 1 | 1 |
| PD | PD0137 | 88 | F | | 24 | LBDN | 6 | 2 | |
| Ctrl | PDC012 | 84 | F | | 8 | | | | |
| iLBD | C106 | 85 | F | frailty, cerebrovascular dementia | 15 | | 1 | 2 | 3 |
| PD | PD0465 | 86 | F | | 48 | | 6 | 1 | |
| Ctrl | PDC058 | 83 | F | | 49 | | | | |

ID: Donor identifier, CoD: Cause of death, PMI: Postmortem interval in hours, NPD: Neuropathological diagnosis, F: Female, M: Male, CTRL: Control, PD: Parkinson’s disease, iLBD: Incidental Lewy body disease, αSyn: α-Synuclein, Tau: Tau protein, Aβ: Amyloid-β, LBDBS: Lewy body disease (brainstem-predominant variant), LBDL: Lewy body disease (limbic stage), LBDE: Lewy body disease (early neocortical stage), LBDN: Lewy body disease (neocortical stage), BP: Bronchopneumonia

**Table S2.** Demographic characteristics, RBD screening questionnaire scores and olfactory deficits in participants with RBD and controls, related to STAR Methods.

| ID | Age | Sex | RBD screening questionnaire | Olfactory dysfunction |
|---|---|---|---|---|
| RBD-1 | 63 | M | 8 | no |
| RBD-2 | 61 | M | 8 | no |
| RBD-3 | 63 | M | 8 | no |
| RBD-4 | 76 | M | 9 | yes |
| RBD-5 | 53 | M | 7 | yes |
| RBD-6 | 67 | M | 7 | yes |
| RBD-7 | 58 | M | 9 | yes |
| RBD-8 | 62 | M | 8 | no |
| RBD-9 | 71 | M | 9 | yes |
| RBD-10 | 77 | M | 8 | no |
| RBD-11 | 64 | M | 9 | yes |
| RBD-12 | 71 | M | 7 | yes |
| RBD-13 | 69 | F | 10 | no |
| RBD-14 | 65 | M | 8 | yes |
| RBD-15 | 63 | M | 8 | yes |
| Ctrl-1 | 59 | M | N/A | N/A |
| Ctrl-2 | 60 | M | N/A | N/A |
| Ctrl-3 | 63 | M | N/A | N/A |
| Ctrl-4 | 50 | M | N/A | N/A |
| Ctrl-5 | 78 | M | N/A | N/A |
| Ctrl-6 | 56 | M | N/A | N/A |
| Ctrl-7 | 79 | M | N/A | N/A |
| Ctrl-8 | 56 | F | N/A | N/A |
| Ctrl-9 | 59 | F | N/A | N/A |
| Ctrl-10 | 58 | M | N/A | N/A |
| Ctrl-11 | 73 | M | N/A | N/A |
| Ctrl-12 | 64 | M | N/A | N/A |
| Ctrl-13 | 56 | M | N/A | N/A |
| Ctrl-14 | 67 | M | N/A | N/A |

ID: Participant identifier, RBD: REM-sleep behavioral disorder
